# DSS-induced colitis reprograms neuron-glia metabolic coupling in the brain

**DOI:** 10.64898/2026.12.13.772739

**Authors:** Rena Kono, Maiko Ono, Tomoteru Yamasaki, Kosei Hirata, Kazuya Ouchi, Akiko Uematsu, Chikara Yamauchi, Eri Yamamoto, Hiromi Tamada, Kazunori Kawamura, Yohei Mikami, Ming-Rong Zhang, Tomokazu Tsurugizawa, Yuhei Takado

## Abstract

Inflammatory bowel disease (IBD) is frequently accompanied by cognitive and affective symptoms, yet the mechanisms linking peripheral intestinal inflammation to brain dysfunction remain incompletely understood. We hypothesized that colitis alters neuron–glia metabolic coupling, which is essential for maintaining brain energy homeostasis and neuronal function. To test this hypothesis, we investigated cerebral energy metabolism in a dextran sulfate sodium (DSS)-induced colitis model using multimodal metabolic imaging and spatial transcriptomics. We observed a striking dissociation between cerebral glucose uptake and downstream pyruvate metabolism. FDG-PET revealed increased glucose uptake, whereas hyperpolarized ^13^C MRSI demonstrated reduced pyruvate-to-lactate conversion, particularly in the hippocampus. Proton magnetic resonance spectroscopy further demonstrated a regionally divergent change in the associations among glutamate, lactate, and myo-inositol, which increased in the hippocampus and decreased in the cortex, indicating a regionally selective reorganization of the metabolite covariance structure. Despite these metabolic alterations, diffusion tensor imaging revealed no overt structural abnormalities. Spatial transcriptomic profiling identified subtle, spatially organized remodeling of astrocyte-associated metabolic and homeostatic gene expression, with limited evidence of classical inflammatory gliosis. These changes were partially reversed during recovery, supporting the interpretation that colitis induces a dynamic metabolic state rather than irreversible brain injury. Notably, treatment with terazosin, an α1-adrenergic receptor antagonist that enhances glycolytic activity, normalized the colitis-induced increase in hippocampal FDG uptake, although colon shortening was not significantly improved and downstream pyruvate metabolism was not restored. The central metabolic response can therefore be modulated pharmacologically without resolution of peripheral disease activity, although it should not be interpreted as independent of it. Together, our findings support a model in which colitis-associated systemic stress disrupts neuron-glia metabolic coupling, producing a reversible, astrocyte-associated metabolic state in the hippocampus before the emergence of overt structural injury.

**Teaser:** Acute colitis transiently disrupts neuron-glia metabolic coupling, particularly in the hippocampus.

## Introduction

The brain, one of the most energy-demanding organs in the body, relies critically on a continuous supply of systemic substrates as well as tightly regulated intrinsic metabolic processes. In recent years, disturbances in energy metabolism have been increasingly recognized as important contributors to neurodegenerative conditions, including Alzheimer’s disease (*1–3*). Among brain cells, astrocytes play a central role in maintaining metabolic homeostasis by regulating substrate uptake, buffering energy demands, and coordinating neuron–glia metabolic coupling (*4*). These properties position astrocytes as key integrators of systemic metabolic states and local energy requirements.

Inflammatory bowel disease (IBD) is an inflammatory disorder of the gastrointestinal tract characterized by recurrent cycles of exacerbation and remission. Beyond its local inflammatory features, IBD is increasingly recognized as a condition associated with systemic inflammatory and metabolic perturbations (*5*). These systemic disturbances may extend beyond the gut and influence brain function. Indeed, IBD has been associated with central nervous system manifestations, including anxiety and mood disturbances (*6–8*), raising the possibility that neurobehavioral symptoms are linked to alterations in cerebral metabolic homeostasis.

Although emerging studies have reported alterations in cerebral metabolism in experimental colitis (*9*, *10*), it remains unclear whether these changes reflect disruption of metabolic coordination between neurons and glia. Because astrocytes dynamically match neuronal energy demand with substrate supply and metabolic support, systemic stress associated with colitis may challenge the capacity of neuron-glia coupling to maintain cerebral energy homeostasis. Moreover, brain energy metabolism involves multiple interconnected processes linking glucose uptake to downstream metabolic fluxes and metabolite pools, yet these components have rarely been examined in an integrated manner.

Here, we hypothesized that systemic stress associated with colitis perturbs neuron-glia metabolic coupling, leading to astrocyte-associated metabolic remodeling before overt structural injury. To test this hypothesis, we combined positron emission tomography (PET) imaging, hyperpolarized ^13^C magnetic resonance imaging (MRI), proton magnetic resonance spectroscopy (^1^H-MRS), diffusion MRI, histology, and spatial transcriptomics to characterize regional and temporal changes in brain metabolism during colitis and recovery.

## Results

### Glucose metabolism is altered in the brain of the mice exposed to DSS

In this study, we utilized a well-established mouse model of acute colitis by administering 2% dextran sulfate sodium (DSS) in drinking water for 7 days (Fig. 1A). This acute DSS exposure led to significant weight loss (Fig. 1B), shortening of the colon and increased spleen weight (Fig. 1C–E), and infiltration of immune cells into the intestinal tissue (Fig. 1F), confirming the reproducibility of the pathological features of colitis.

**Figure 1.**
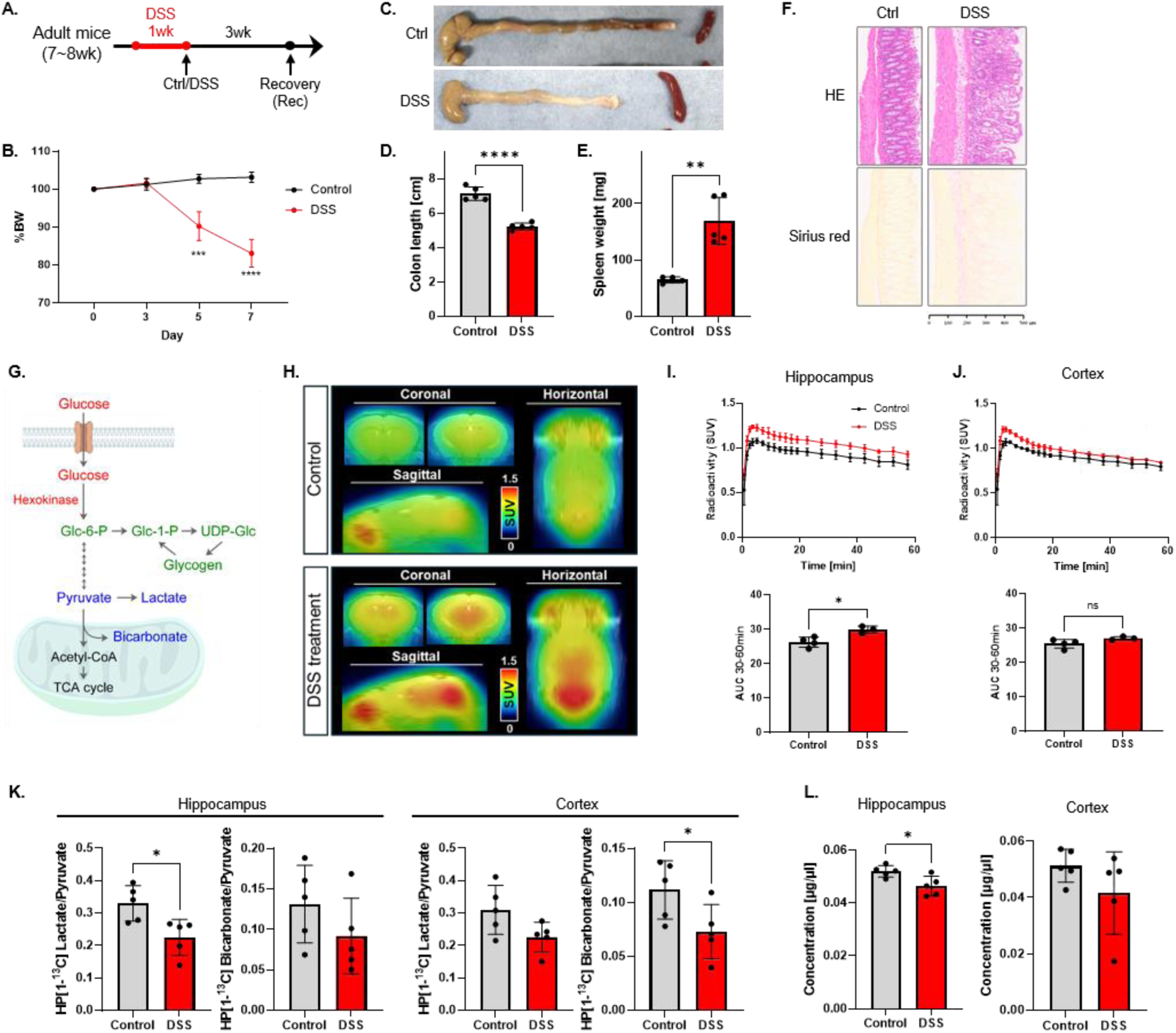
DSS-induced colitis is associated with brain-wide alterations in glucose metabolism. (A) Experimental timeline of DSS-induced colitis. (B) Time course of body weight changes during DSS treatment. n = 5 mice per group. \*\*\**p* < 0.001, \*\*\*\**p* < 0.0001, multiple unpaired *t*-tests with Welch correction. (C) Representative gross images of the colon and spleen. (D) Colon length in control and colitis mice after 7 days of DSS treatment. n = 5 mice per group. \*\*\*\**p* < 0.0001, unpaired Student’s *t*-test. (E) Spleen weight in control and colitis mice after 7 days of DSS treatment. n = 4 (control) and 5 (DSS) mice. **p < 0.01, unpaired Student’s *t*-test. (F) Representative histological images of colon sections stained with hematoxylin and eosin (HE) and Sirius Red. (G) Schematic diagram of glucose metabolism, including glycolysis, lactate production, the tricarboxylic acid (TCA) cycle, and glycogen synthesis. (H) Representative PET images generated by averaging dynamic scan data from 30 to 60 min after intravenous administration of 2-[18F]fluorodeoxyglucose (FDG). FDG-PET images are superimposed on an MR image template. Voxel values represent standardized uptake value (SUV). (**I**, **J**) FDG time–activity curves (upper) and area under the curve (AUC) from 30 to 60 min post-injection (lower) in the hippocampus (I) and cortex (J). n = 4 (control) and 3 (DSS). \**p* < 0.05; ns, not significant; unpaired Student’s *t*-test. (K) Quantification of the [1-13C]lactate-to-[1-13C]pyruvate and [13C]bicarbonate-to-[1-13C]pyruvate ratios in hippocampus- and cortex-containing regions. 13C MRSI was initiated 4 s after injection of hyperpolarized [1-13C]pyruvate. n = 5 mice per group. \**p* < 0.05, unpaired Student’s *t*-test. (L) Glycogen concentrations in the hippocampus (left) and cortex (right). n = 5 mice per group. \**p* < 0.05, unpaired Student’s *t*-test. All data are presented as mean ± SD.

Glucose is the principal energy substrate for the mammalian brain, and its dysregulation contributes to a wide range of neurological disorders. To evaluate alterations in glucose-related brain metabolism (Fig. 1G) in colitis mice, we applied two complementary imaging approaches. First, we conducted 2-[^18^F]fluorodeoxyglucose (FDG)-PET imaging, which reflects glucose transport and phosphorylation mediated by GLUT1 and hexokinase, respectively. The retention of FDG was increased in multiple brain regions in colitis mice compared to control mice (Fig. 1H). The increase in FDG retention was significant in the hippocampus but not in the cortex (Fig. 1I, J). Next, we assessed *in vivo* pyruvate metabolism, a metabolic process downstream of glucose uptake, in the brain. Hyperpolarized [1-^13^C]pyruvate metabolic imaging enables the assessment of pyruvate-to-lactate conversion and PDH-mediated oxidative pyruvate metabolism through the detection of [1-^13^C]lactate and [^13^C]bicarbonate, respectively (Fig. 1G). We found a significant decrease in the hippocampal lactate-to-pyruvate ratio and the cortical bicarbonate-to-pyruvate ratio following 1 week of DSS treatment (Fig. 1K). To further assess the metabolic resilience of these regions, we examined brain glycogen, which serves as a critical buffer during periods of high energy requirement. We found that both the hippocampus and cortex showed a similar trend toward reduced glycogen; however, the decrease was statistically significant only in the hippocampus (Fig. 1L). These results suggest that glucose metabolism–related pathways are altered at multiple regions in the brains of DSS-induced colitis model mice, with more pronounced changes in the hippocampus than in the cortex.

### Acute colitis induces greater remodeling of hippocampal metabolism- and astrocyte-associated transcriptional programs compared with the cortex

Although we detected widespread dysregulation of glucose metabolism in the colitis brain, diffusion tensor imaging revealed no major structural abnormalities. Analysis of fractional anisotropy (FA), mean diffusivity (MD), radial diffusivity (RD), and axial diffusivity (AD) revealed no substantial differences between control and colitis mice across brain regions or structural connectivity networks (Supplementary Fig. 1).

Next, we examined whether metabolic changes were accompanied by coordinated transcriptional remodeling. Spatial transcriptomic analysis was performed on sagittal brain sections encompassing the hippocampus and cortex from control mouse, colitis mouse (DSS), and mouse that underwent a 3-week recovery period after colitis induction (Rec). Unsupervised clustering primarily segregated individual spots by anatomical region (Fig. 2A, B). Consistent with previous reports (*11*), DSS treatment elevated the expression of *Lcn2*, *S100a8*, and *S100a9*, a signature that persisted even after a 3-week recovery period (Fig. 2C). Spatially, the elevation of the neurotoxic factor *Lcn2* was prominent in the hindbrain, whereas the inflammatory alarmins *S100a8* and *S100a9* were focally enriched in the cortex and midbrain. These results support the robustness of the spatial transcriptomic dataset. In contrast, expression changes in markers for reactive astrocytes (*Gfap*, *Vim*) and reactive microglia (*Itgam*, *Cd68*) were minimal (Fig. 2D, E).

**Figure 2.**
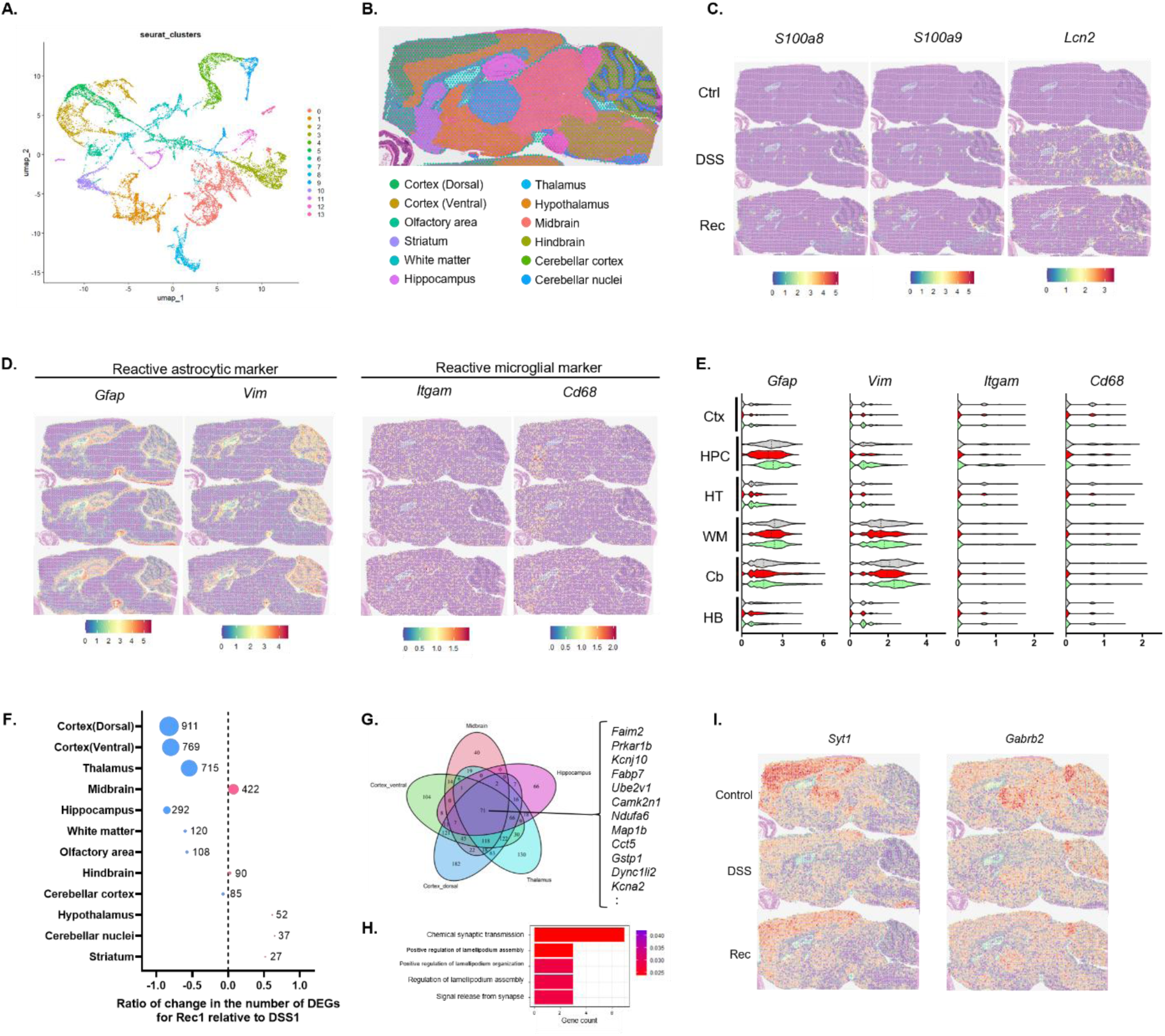
Colitis induces region-specific and temporally dynamic transcriptional changes in the brain. (A) UMAP visualization of spatial transcriptomic data from sagittal brain sections of control, 1 week after colitis induction (DSS), and 3-week recovery (Rec) mice, colored by clusters (left) and experimental condition (right). (B) Spatial clustering map of a representative control brain section with manual annotation of predominant brain regions based on the Allen Mouse Brain Atlas. (C) Spatial expression patterns of *S100a8*, *S100a9*, and *Lcn2* across the control, DSS, and recovery groups. (D) Spatial expression patterns of reactive astrocytes markers (*Gfap*, *Vim*) and reactive microglial markers (*Itgam*, *Cd68*) across the control, DSS, and recovery groups. (E) Violin plots showing expression levels of the genes shown in (D) across brain regions: cortex (Ctx), hippocampus (HPC), hypothalamus (HT), white matter (WM), cerebellum (Cb), and hindbrain (HB). (F) Temporal changes in the number of differentially expressed genes (DEGs) across brain regions during the activation and recovery phases of colitis. DEGs were defined as adjusted *p* < 0.05 and |log2 fold change| > 0.5. Blue dots indicate regions with more DEGs during DSS than recovery whereas red dots indicate the opposite. Numbers indicate DEG counts at 1 week post-DSS, ordered in descending magnitude. (G) Venn diagram showing the overlap of DEGs among the five brain regions with the highest DEG counts at 1 week post-DSS, highlighting representative genes among the 71 commonly downregulated genes. (H) Gene Ontology (GO) Biological Process enrichment analysis of the 71 shared downregulated genes. (I) Spatial expression patterns of representative synaptic genes *Syt1* (Synaptotagmin 1) and *Gabbr2* (GABA_B_ receptor subunit 2). Spatial transcriptomic analysis was performed using one mouse for each experimental condition (control, DSS, and Rec; n = 1 per condition).

To examine the spatiotemporal patterns of transcriptional changes induced by DSS, we performed differential expression analysis comparing the DSS and Rec groups with the control group for each brain region (Fig. 2F). The cortex, thalamus, hippocampus, white matter, and olfactory regions showed a transient increase in DEGs in the immediate post-colitis period that decreased during recovery. In contrast, the midbrain, hindbrain, and cerebellar cortex showed relatively stable DEG numbers, whereas the hypothalamus and striatum exhibited a delayed response with more DEGs during recovery than during the immediate post-colitis period. Among the five regions with the highest DEG counts in the immediate post-colitis period, including the cortex and hippocampus, 71 downregulated genes were shared (Fig. 2G). These shared genes included synaptic proteins such as *Camk2n1* (encoding calcium/calmodulin-dependent protein kinase II inhibitor 1) and *Kcna2* (encoding Kv1.2), as well as astrocyte-enriched genes such as *Kcnj10* (encoding Kir4.1) and *Fabp7* (encoding BLBP). Overrepresentation analysis revealed significant enrichment of pathways related to synaptic function and oxidative phosphorylation (Fig. 2H). Spatial expression maps of representative synaptic genes, including *Syt1* (encoding synaptotagmin 1) and *Gabbr2* (encoding the GABA_B_ receptor subunit 2), confirmed their high baseline expression in the cortex and thalamus, respectively. Both genes were downregulated in the immediate post-colitis period, followed by partial recovery during the recovery phase (Fig. 2I).

Collectively, these findings indicate that DSS-induced colitis elicits region-dependent transcriptional changes across the brain, with coordinated downregulation of synapse-related and astrocyte-associated genes emerging as a common transcriptional signature across multiple brain regions. These observations prompted us to further investigate astrocyte-associated transcriptional changes in the hippocampus and cortex. Astrocytes play a central role in brain energy metabolism by regulating glucose uptake, glycogen storage, and lactate supply to neurons, thereby supporting neuronal function (*4*). To investigate whether astrocytic transcriptional signatures are associated with the differential metabolic responses of the hippocampus and cortex, we used STdeconvolution to estimate cell-type proportions and identify astrocyte-enriched spots. In the hippocampus, unsupervised clustering isolated a distinct astrocyte-enriched subcluster, which was used for subsequent analysis (Fig. 3A, Supplementary Fig. 2A). In contrast, no comparable enrichment of astrocyte-associated topics was identified in the cortex; therefore, all cortical spots were included in the regional analysis (Fig. 3D, Supplementary Fig. 2B).

**Figure 3.**
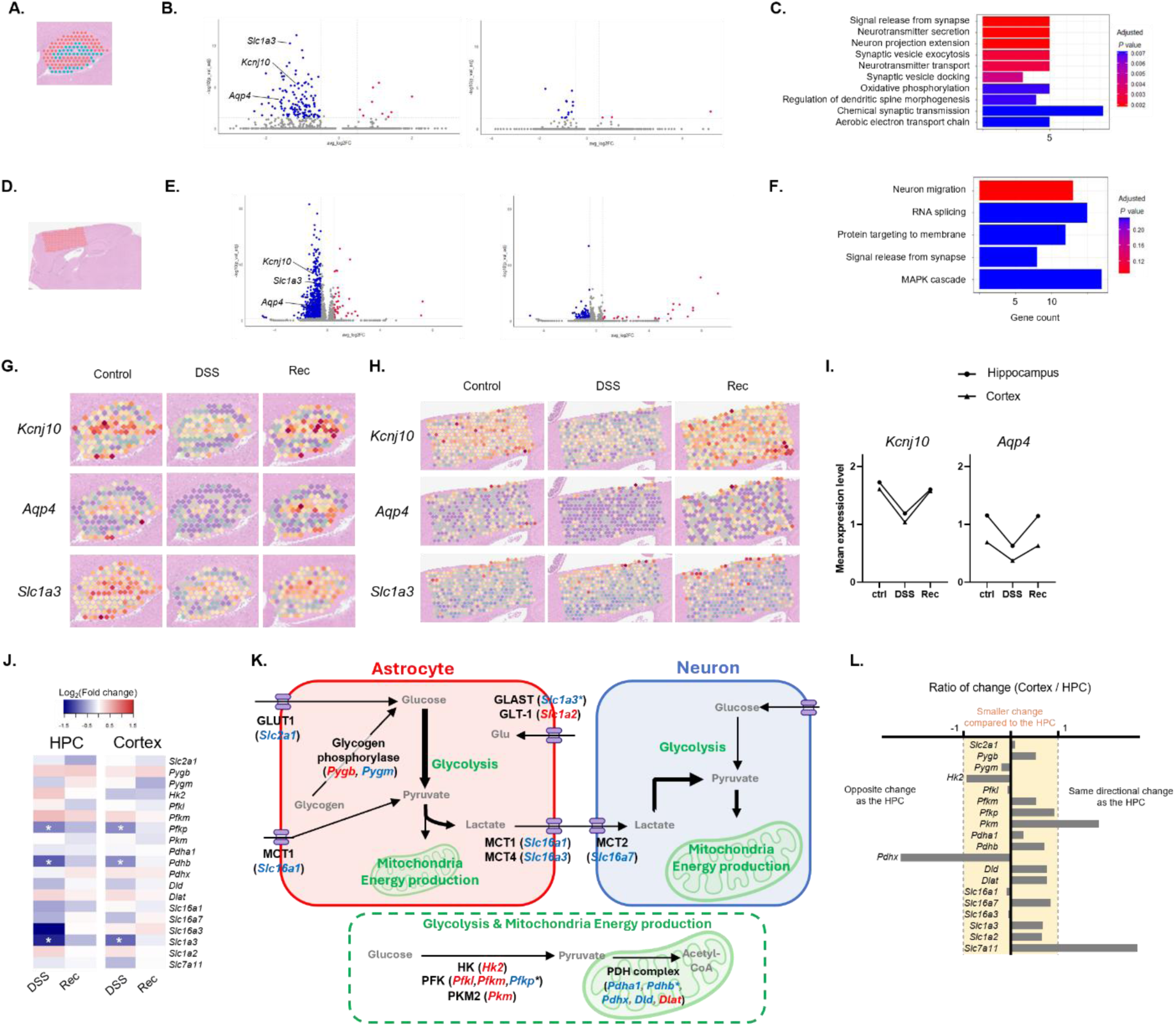
Astrocyte-associated transcriptional and metabolic gene alterations are prominent in the hippocampus. (A) Spatial distribution of hippocampal spots included in the analysis. (B) Volcano plots comparing DSS vs. control and recovery (Rec) vs. control in hippocampal regions outside the neuronal cell layers. DEGs were defined as adjusted *p* < 0.05 and |log2 fold change| > 0.5. (C) GO Biological Process enrichment analysis of genes downregulated after 1-week DSS treatment in hippocampal regions outside the neuronal cell layers. (D) Spatial distribution of cortical spots included in the analysis. (E) Volcano plots comparing control vs. DSS and control vs. Rec in cortical spots. (F) GO Biological Process enrichment analysis of genes downregulated after 1-week DSS treatment in the cortex. (**G**, **H**) Spatial expression patterns of astrocyte-enriched genes *Kcnj10*, *Aqp4*, and *Slc1a3* in the hippocampus (G) and cortex (H). (I) Mean expression levels of *Kcnj10* and *Aqp4* across experimental conditions in the hippocampus and cortex. (J) Heatmap of glycolysis- and astrocyte–neuron lactate shuttle (ANLS)-related genes in the hippocampus and cortex. Log2 fold changes relative to control are color-coded; asterisks denote DEGs. (K) Schematic illustrating the roles of proteins encoded by genes in (J) in astrocyte–neuron metabolic coupling. Genes downregulated after DSS in the hippocampus are shown in blue, and upregulated genes in red. (L) Bar plot showing the relative magnitude and direction of gene expression changes in the cortex relative to the hippocampus. Positive values indicate changes in the same direction as in the hippocampus, whereas negative values indicate opposite changes. Values represent the ratio of log2 fold changes (cortex/hippocampus).

In colitis mouse, astrocyte-enriched hippocampal spots showed significant downregulation of key homeostatic markers, including *Slc1a3* (encoding GLAST, glutamate transporter), *Kcnj10*, and *Aqp4* (encoding aquaporin 4, an astrocytic water channel) (Fig. 3B, G). These changes were associated with enrichment of pathways related to neurotransmitter regulation and oxidative phosphorylation (OXPHOS) (Fig. 3C). While the cortex showed a similar downward trend in several astrocyte-enriched genes, no functional categories reached statistical significance (Fig. 3E, F, H). These transcriptional alterations largely subsided during the recovery phase in both regions (Fig. 3I).

Astrocytic gap-junction transcripts behaved differently from the astrocytic transporter module. Using the annotated hippocampal and dorsal cortical clusters, the reference genes reproduced the reductions described above: hippocampal Aqp4, Slc1a3 and Kcnj10 fell by -0.73, -0.81 and -0.66 in log2 fold change (adjusted P = 0.0013, P < 0.0001 and P < 0.0001), with corresponding cortical values of -0.22, -0.44 and -0.57 (adjusted P < 0.0001). Over the same comparison, Gja1 (connexin 43) was only modestly reduced in the hippocampus (−0.35, P = 0.0082) and did not survive genome-wide correction (adjusted P = 1.0), and was unchanged in the cortex (−0.08, P = 0.07); Gjb6 (connexin 30) was increased in the cortex (+0.35, adjusted P < 0.0001); and Panx1 was unchanged in both regions. Gfap did not change in the DSS phase in either region (hippocampus -0.11, cortex +0.07; both P > 0.17). During recovery, no gene in this panel differed from control after genome-wide correction in either region. Suppression of the astrocytic homeostatic and metabolic transporter programme was therefore selective, was not accompanied by a parallel loss of gap-junction transcripts, and was largely reversible (Supplementary Table 1).

We next examined genes involved in glycolysis and mitochondrial metabolism, using the same spot sets as above: the astrocyte-enriched hippocampal subcluster and, for the cortex, all spots within the selected region of interest. The expression of Pfkp (encoding phosphofructokinase) and Pdhb (encoding pyruvate dehydrogenase subunit β) was significantly reduced in colitis mouse (Fig. 3J, K). Lactate transporters (Slc16a1, Slc16a3, and Slc16a7) also showed consistent downward trends, suggesting impairment of the astrocyte-neuron lactate shuttle (ANLS). Although these metabolic genes were altered in the same direction in both regions, the magnitude of downregulation was consistently greater in the hippocampus (Fig. 3J, L). These results suggest that astrocytic metabolic support is preferentially impaired in the hippocampus in DSS-induced colitis, potentially contributing to the heightened metabolic vulnerability of this region.

### DSS exposure drives hippocampus-predominant neurochemical remodeling with reorganization of astrocyte–neuron metabolic coupling

To determine whether the observed metabolic and transcriptional changes were reflected in neurochemical composition, we performed *in vivo* ^1^H-MRS. Because ^1^H-MRS reflects steady-state metabolite pools rather than dynamic metabolic fluxes, a repeated DSS exposure paradigm was used to assess the cumulative and persistent effects of chronic colitis on the brain (Fig. 4A). Mice exhibited reproducible cycles of weight loss and recovery across DSS exposures, indicating a consistent systemic response (Fig. 4B). Metabolites were included on the basis of their median CRLB in the control animals rather than by discarding individual estimates (Methods; Supplementary Table 2), so that every animal contributes to every variable (Fig. 4C,D; Supplementary Fig. 3A). Across the 88 spectra analyzed (44 cortex, 44 hippocampus), the two metabolites central to the interpretation developed below were among the best conditioned: glutathione (control median CRLB 7% in the cortex and 8% in the hippocampus) and phosphocreatine (8% and 5.5%), comparable to glutamate (3% and 3%) and myo-inositol (4% and 4%), and better conditioned than lactate (13% and 15%) and glucose (17% and 22%) (Supplementary Table 2).

**Figure 4.**
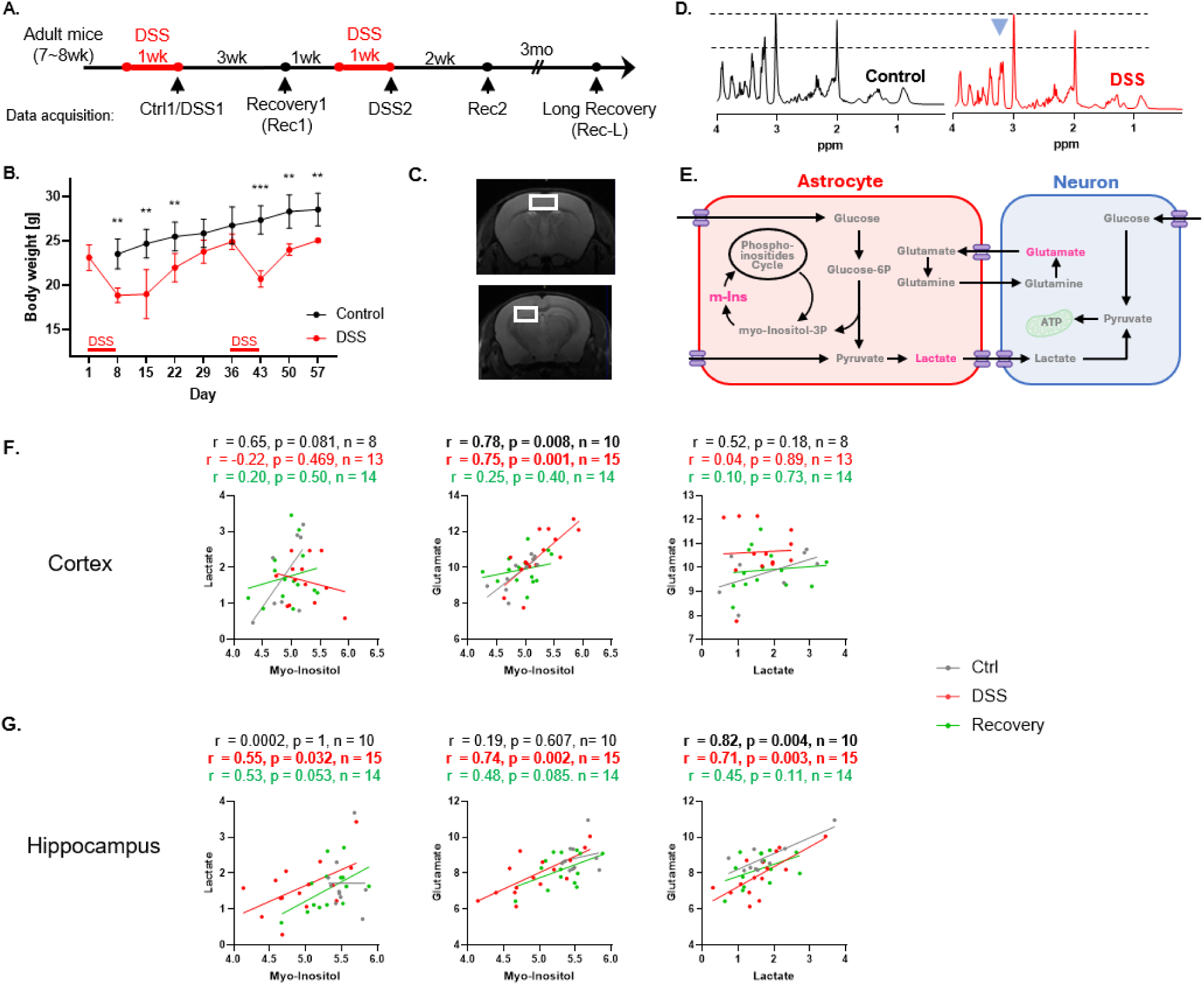
Repeated DSS exposure alters hippocampal neurochemical balance and metabolic coupling. (A) Experimental timeline of the 1H-MRS study. To model recurrent intestinal inflammation, a second DSS administration cycle was performed after a 4-week recovery period following the first DSS administration. (B) Body weight changes throughout the experimental timeline. Data are presented as mean ± SD. n = 5 (Control, all time points), 8 (DSS, days 1 and 8), 7 (DSS, days 15–50), and 3 (DSS, day57) mice. \*\**p* < 0.01, \*\*\**p* < 0.001, multiple unpaired *t*-tests with Welch correction. (C) Representative Volumes of interest (VOIs) positioned in the cortex (upper) and hippocampus (lower) for 1H-MRS acquisition, superimposed on coronal T2-weighted MR images. (D) Representative hippocampal 1H-MRS spectra from control and colitis mice , with the blue arrow indicating the taurine peak. (E) Schematic diagram of astrocyte–neuron crosstalk in energy metabolism and the glutamate–glutamine cycle. (**F**, **G**) Correlation analyses among lactate, glutamate, and myo-inositol concentrations in the cortex (F) and hippocampus (G). MRS data were grouped as control (Ctrl; normal water), DSS (DSS1 and DSS2), and recovery (Rec1 and Rec2). Correlation coefficients were calculated using Pearson’s or Spearman’s rank correlation. Corresponding correlation coefficients (r or ρ) and p values are shown. Correlation coefficients and corresponding *p* values are shown in each panel.

Glutathione was stable across the disease course in both regions. Hippocampal concentrations were 1.51 ± 0.11 mM in control animals, 1.46 ± 0.23 mM during the first DSS cycle and 1.43 ± 0.31 mM at the first recovery; the corresponding cortical values were 1.69 ± 0.29, 1.75 ± 0.31 and 1.70 ± 0.33 mM. In the seven mice measured at all four cycle time points, a within-animal comparison of active (DSS1, DSS2) with recovery (Rec1, Rec2) phases showed no change in either region (cortex, 1.67 versus 1.65 mM, P = 0.76; hippocampus, 1.39 versus 1.43 mM, P = 0.57; paired t test). The lower cortical glutathione in the 7-month-old control and third-recovery groups (1.44 ± 0.21 and 1.35 ± 0.13 mM) reflected age rather than inflammation, as these groups did not differ from each other. Phosphocreatine behaved differently, and regionally. In the cortex, phosphocreatine was higher during both active DSS cycles than during the intervening recovery phases (4.31 ± 0.40 and 4.01 ± 0.57 mM versus 3.53 ± 0.43 and 3.56 ± 0.34 mM); the within-animal comparison gave 4.16 versus 3.55 mM (n = 7, P = 0.0040 by paired t test, P = 0.016 by Wilcoxon signed-rank test), which remains significant after Bonferroni correction for the eight comparisons performed. Total creatine did not change significantly over the same cycles (Cr, 3.25 versus 3.42 mM, P = 0.54; Cr+PCr, 7.41 versus 6.97 mM, P = 0.13), and PCr/Cr changed in the same direction without reaching significance (1.30 versus 1.05, P = 0.057). No corresponding cycling was present in the hippocampus (4.59 versus 4.49 mM, P = 0.36). Because the separation of creatine and phosphocreatine by spectral fitting is ill-conditioned, the phosphocreatine values should be interpreted together with the unchanged Cr+PCr total.

Among energy-related metabolites, hippocampal taurine showed significant cyclical reductions following each DSS exposure, whereas cortical changes were comparatively modest (Supplementary Fig. 3B). Hippocampal glucose showed a similar cyclical pattern, although these changes did not reach statistical significance. Creatine levels remained largely stable across DSS cycles, whereas hippocampal lactate levels tended to remain lower after the second DSS cycle, suggesting a possible cumulative effect of colitis on lactate homeostasis.

Metabolites associated with neuronal and glial function also exhibited dynamic changes. The glutamate-to-GABA ratio (Glu/GABA), reflecting excitatory-inhibitory balance, showed a transient increase immediately after DSS exposure, suggesting a potential shift toward increased excitability (Supplementary Fig. 3C). Total N-acetylaspartate (tNAA), an indicator of neuronal integrity, showed a decreasing trend in the hippocampus while showing an opposite trend in the cortex. Total choline, a marker of membrane turnover and glial activity, exhibited the most pronounced colitis-induced changes, showing a ∼40% cyclical reduction in the hippocampus and smaller changes in the cortex. Myo-inositol, an astrocyte-enriched osmolyte, displayed a transient decrease followed by recovery in the hippocampus, while remaining relatively stable in the cortex. Importantly, most hippocampal metabolites returned to near-control levels three months after the second DSS cycle, indicating long-term recovery despite acute metabolic sensitivity.

To further examine astrocyte–neuron metabolic coupling (Fig. 4E), we analyzed pairwise correlations among lactate, glutamate, and myo-inositol. In the hippocampus, the lactate-myo-inositol correlation rose from r = 0.00 in control animals to r = 0.55 during DSS, and the glutamate-myo-inositol correlation from r = 0.19 to r = 0.74, whereas the glutamate-lactate correlation, already high in control animals (r = 0.82), was essentially maintained (r = 0.71). In the cortex the opposite pattern was observed: the lactate-myo-inositol correlation fell from r = 0.65 to r = -0.22 and the glutamate-lactate correlation from r = 0.52 to r = 0.04, while the glutamate-myo-inositol correlation was preserved (r = 0.78 to r = 0.75) (Fig. 4F,G). Coefficients are reported descriptively; no inferential comparison between groups was performed. Global metabolite covariance analysis showed a correspondingly greater change in the hippocampus (Supplementary Fig. 3D).

Collectively, these findings suggest that chronic DSS-induced colitis is associated with hippocampus-predominant neurochemical remodeling and reorganization of astrocyte–neuron metabolic coupling.

### Adrenergic modulation attenuates colitis-induced metabolic alterations in the hippocampus

Because astrocytic functions are strongly regulated by noradrenergic input (*12*), we next examined the central noradrenergic system using [^18^F]FMeNER-PET, which measures norepinephrine transporter (NET) availability (Fig. 5A). NET availability was largely unchanged in the hippocampus and cortex but was significantly reduced in the hindbrain, particularly within the pontine region, following colitis induction (Fig. 5B). Because this region contains the locus coeruleus and other noradrenergic nuclei that provide widespread projections throughout the brain, these findings suggest that colitis alters brainstem noradrenergic networks.

**Figure 5.**
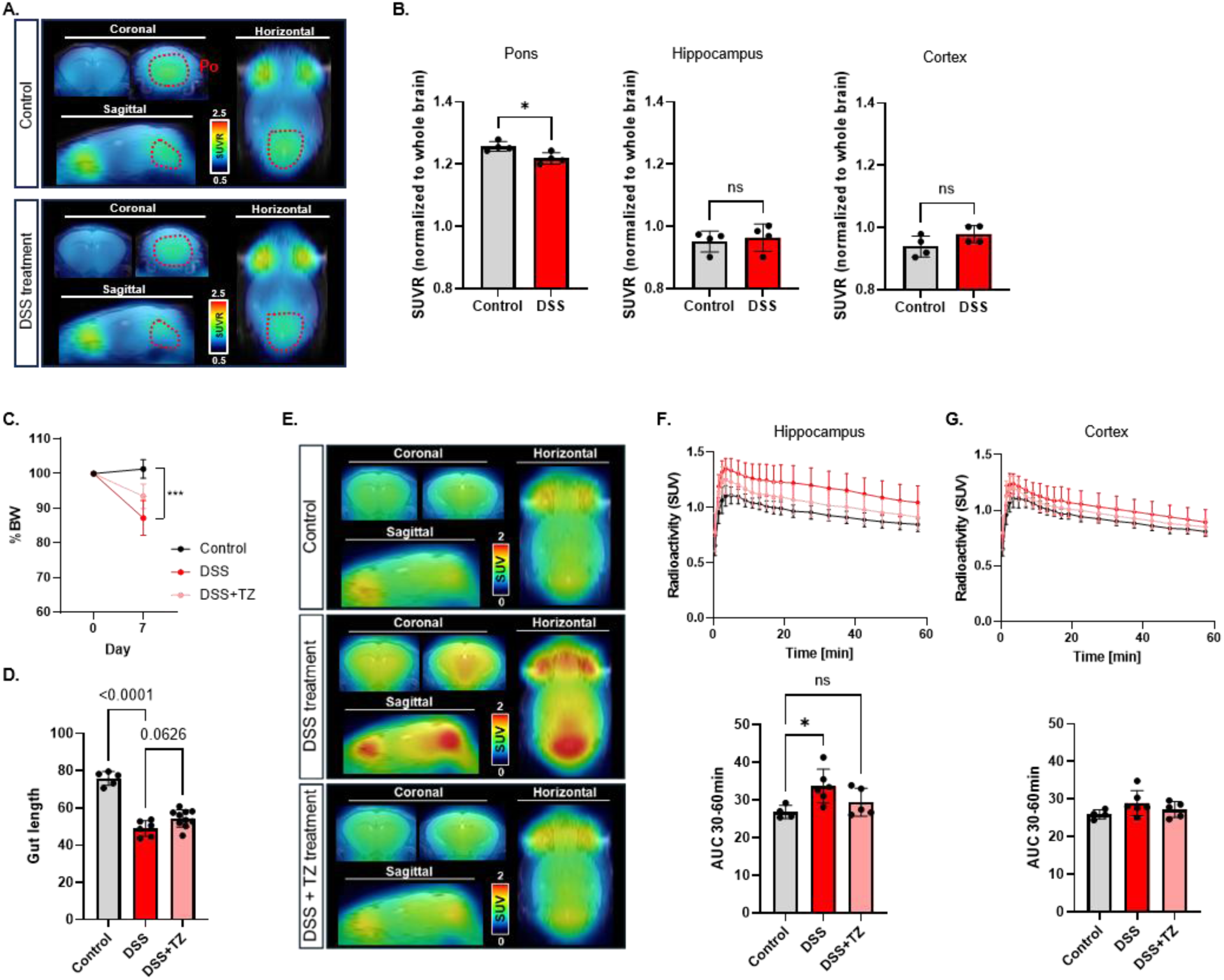
Terazosin partially normalizes colitis-induced brain glucose metabolic alterations. (A) Representative [18F]FMeNER-PET SUVR images from 30 to 90 min post-injection in control and colitis mice, using the whole brain as the reference region. PET images are superimposed on an MR image template. (B) [18F]FMeNER SUVRs from 30 to 90 min post-injection in the pons, hippocampus, and cortex, using the whole brain as the reference region. n = 4 mice per group. \**p* < 0.05; ns, not significant; unpaired Student’s *t*-test (Pons and Hippocampus) and Mann-Whitney test (Cortex). (C) Body weight changes following DSS administration with or without terazosin (TZ) treatment. n = 5 (control), 7 (DSS) and 7 (DSS+TZ) mice. \*\*\**p* < 0.001, Day 7 data were analyzed using the Kruskal–Wallis test followed by Dunn’s multiple comparisons test. (D) Colon length measurements across experimental groups. n = 5 (control), 6 (DSS), and 9 (DSS+TZ). Exact *p* values are shown in the figure; One-way ANOVA followed by Tukey’s multiple comparisons test. (E) Representative FDG-PET SUV images from 30 to 60 min post-injection in control, DSS, and DSS+TZ mice. PET images are superimposed on an MR image template. (**F**, **G**) FDG time–activity curves (upper) and AUC from 30 to 60 min post-injection (lower) in the hippocampus (F) and cortex (G). n = 4 (control), 6 (DSS), and 5 (DSS+TZ). \**p* < 0.05; ns, not significant; One-way ANOVA followed by Tukey’s multiple comparisons test. All data are presented as mean ± SD.

We next examined whether pharmacological modulation of adrenergic signaling influences DSS-associated alterations in brain glucose metabolism using terazosin (TZ), an α1-adrenergic receptor antagonist. Co-administration of TZ during DSS exposure didn’t significantly improve body-weight loss and colon shortening (Fig. 5C,D). Notably, FDG-PET revealed that TZ normalized the colitis-induced increase in hippocampal glucose uptake, whereas cortical glucose uptake was minimally affected (Fig. 5E–G). In contrast, hyperpolarized 13C MRSI suggested that TZ did not restore downstream pyruvate metabolism and instead showed a trend toward further reductions in pyruvate-to-lactate and pyruvate-to-bicarbonate conversion (Supplementary Fig. 4). Together, these findings indicate that adrenergic signaling contributes to the regulation of hippocampal metabolic responses during colitis.

## Discussion

In this study, we demonstrate that DSS-induced colitis triggers a profound reprogramming of brain energy metabolism. Despite increased cerebral glucose uptake measured by FDG-PET, hyperpolarized ^13^C MRSI revealed alterations in downstream pyruvate metabolism, accompanied by depletion of brain glycogen stores and enhanced covariance among glutamate, lactate, and myo-inositol. Spatial transcriptomic analysis further revealed coordinated alterations in astrocyte-enriched genes involved in neurotransmitter homeostasis, ion buffering, and energy metabolism, whereas classical markers of reactive gliosis showed only limited changes. In addition, [^18^F]FMeNER-PET identified reduced NET availability in the hindbrain, suggesting alterations in neuromodulatory systems known to regulate astrocytic metabolic function. Pharmacological inhibition of α-noradrenergic signal improved the aberrant glucose uptake induced by colitis. Together, these findings support a model in which systemic stress associated with colitis induces dynamic and largely non-degenerative metabolic reorganization in the brain potentially reflecting disrupted neuron-glia metabolic coupling.

Under physiological conditions, cerebral glucose uptake and downstream metabolism are tightly coordinated to meet the energetic demands imposed by neuronal activity (*13*). Against this background, the metabolic phenotype observed following colitis induction is unexpected. Our findings reveal a divergence between increased glucose uptake and reduced downstream metabolic processing, indicating that enhanced glucose uptake does not necessarily translate into downstream utilization. One possible explanation is that the marked body weight loss accompanying DSS-induced colitis reflects a state of systemic energetic stress that challenges cerebral energy homeostasis. Under these conditions, increased glucose uptake may represent a compensatory response to maintain energy availability, whereas reduced downstream metabolic processing may indicate a limitation in the capacity to efficiently utilize incoming substrates. Consistent with this interpretation, brain glycogen, that is mobilized under conditions of increased energetic demand or limited glucose availability (*14*), was reduced, particularly in the hippocampus.

Astrocytes play a central role in coordinating brain energy metabolism and neuronal activity (*15*). Beyond their established multiple functions in local metabolic support, astrocytes form extensive interconnected networks that distribute metabolites and signaling molecules across large brain territories (*16*, *17*). Through these properties, astrocytes are increasingly recognized as active regulators of regional metabolic states rather than passive support cells. Previous studies have shown that disruption of these networks impairs lactate-dependent support of neuronal plasticity during stress (*18*), highlighting the importance of astrocytes in maintaining metabolic support under conditions of increased energetic demand.

Consistent with this role, the coordinated changes observed among downstream metabolites provide additional evidence of altered astrocyte-associated neurometabolic regulation. Under physiological conditions, glucose is flexibly partitioned among multiple metabolic pathways, including neurotransmitter cycling and glycolysis, through coordinated interactions between neurons and astrocytes. Consequently, although glutamate and lactate are mechanistically linked through astrocyte–neuron metabolic interactions (*4*, *19*), the tissue concentrations of both metabolites are also influenced by multiple independent processes, including anaplerotic metabolism, metabolism in other cell types, and substrate exchange across the blood–brain barrier (*20*, *21*). Likewise, myo-inositol primarily reflects astrocyte-associated osmotic and metabolic homeostasis (*22*, *23*). The increased covariance among these metabolites in the hippocampus is therefore consistent with reduced neurometabolic flexibility, with multiple metabolic pathways becoming more tightly coordinated under systemic energetic stress. Together with the altered glucose uptake and downstream metabolic flux described above, these findings suggest that neurometabolic regulation becomes reorganized under colitis-induced systemic stress. Importantly, these alterations occurred in the absence of overt structural injury, indicating that metabolic reorganization reflects an early disturbance of neuron-glia metabolic coordination in the hippocampus, occurring in the absence of detectable structural abnormalities.

Of the two metabolites nominated as candidate network cargo, glutathione was invariant across the inflammatory cycle in both regions, whereas cortical phosphocreatine tracked disease activity, rising during active colitis and falling at recovery across two successive cycles, with no equivalent cycling in the hippocampus. The transcriptional data point in the same direction: during the DSS phase the astrocytic transporter module was strongly suppressed while connexin transcripts were preserved, and cortical Gjb6 was increased. If this pattern holds at the protein level, the structural substrate for gap-junctional coupling would remain in place while the machinery that supplies it is transiently downregulated, a configuration in which network connectivity could be intact while its metabolic cargo is diminished. Transcript abundance is nevertheless a poor proxy for junctional coupling, which is set post-translationally through connexin trafficking, phosphorylation and hemichannel gating, so functional measurement remains necessary.

The covariance analysis reported here describes statistical dependence among metabolite pools measured within a single voxel across animals; it does not measure inter-regional metabolite routing. Our data therefore speak to astrocytic metabolic state rather than to astrocytic coupling. This distinction matters because two of the metabolites quantified here with high fit precision, glutathione and phosphocreatine, have recently been nominated as candidate cargo molecules small enough to traverse astrocytic connexin-43 channels within the gap-junction-coupled networks that selectively interconnect distant brain regions in vivo(*17*, *24*, *25*). Gap-junctional coupling was not measured in the present study, and connexin expression was examined only at the transcript level. The decisive experiment is to repeat these measurements, in particular of glutathione and phosphocreatine, in inducible astrocyte-specific connexin-43/connexin-30-deficient mice: a metabolite whose covariance structure is unchanged by the loss of coupling is not reporting the network.

The transcriptional changes observed in the present study were broadly concordant with these functional and metabolic alterations and further pointed toward astrocyte-associated metabolic remodeling. Astrocytes substantially contribute to the FDG-PET signal (24, 25), and the elevated Hk2 expression is compatible with the increased FDG-PET signal (Fig. 1H-J), given the role of hexokinase in intracellular phosphorylation and metabolic trapping of FDG (26). Previous reports have shown that FDG accumulation correlates with hexokinase expression in cancer cells (27, 28). In contrast, the relationship between FDG-PET signals and GLUT1 expression, which contributes to glucose uptake from the circulation into the brain, is less straightforward (29), consistent with our observation of slightly reduced Slc2a1 expression despite increased FDG-PET signals. Brain glycogen stores, which are predominantly localized within astrocytes (30), were reduced following colitis induction (Fig. 1L), and this may be related to the trend toward increased Pygb expression, given that PYGB is the predominant glycogen phosphorylase isoform in adult brain rather than PYGM (31). Reduced expression of the astrocytic lactate transporters Slc16a1 and Slc16a3 may be associated with the decreased pyruvate-to-lactate flux (Fig. 1K), although the contribution of lactate dehydrogenase could not be evaluated because its expression was not detected in our transcriptomic dataset. Similarly, decreased expression of genes encoding components of the PDH complex is consistent with the reduced pyruvate-to-bicarbonate flux (Fig. 1K). Notably, these changes occurred without robust induction of classical reactive gliosis markers such as Gfap and Vim (32), suggesting that intestinal inflammation induces metabolic and homeostatic remodeling of astrocytes rather than classical inflammatory activation. Such remodeling may compromise the capacity of astrocytes to support neuron-glia metabolic coupling under systemic stress.

Because astrocytic metabolic functions are strongly influenced by noradrenergic neuromodulation (12), we examined the noradrenergic system using [^18^F]FMeNER-PET imaging. We observed reduced NET availabilities in the hindbrain, a region encompassing the locus coeruleus and other noradrenergic nuclei. As these nuclei provide widespread noradrenergic projections throughout the brain (*19*, *26*, *27*)the possibility that central noradrenergic regulation is altered in colitis mice. Although a causal relationship remains to be established, disrupted brainstem noradrenergic signaling may represent one upstream mechanism contributing to the astrocyte-associated metabolic reorganization.

An additional insight emerged from pharmacological intervention with terazosin, an α1-adrenergic receptor antagonist. Astrocytes express α1-adrenergic receptors, through which noradrenaline evokes intracellular Ca²⁺ signals and modulates astrocytic functions, including glutamate uptake and gap-junction closure (35–38). Previous studies have reported that terazosin improved colitis-induced peripheral pathology, including colon length and inflammatory responses, through anti-inflammatory effects and enhancement of glycolysis via PGK1 (39). Terazosin is also known to enhance glycolysis through direct activation of PGK1, independently of its α1-adrenergic receptor antagonism (39). In contrast, although terazosin did not significantly improve colon shortening in the present study, it normalized the colitis-induced increase in hippocampal FDG uptake. This dissociation suggests that metabolic alterations in the CNS do not necessarily parallel the morphological severity of intestinal pathology and supports the possibility that terazosin modulates impaired cerebral metabolic regulation independently of complete resolution of peripheral pathology. Whether this effect is mediated through α 1-adrenergic signaling, PGK1-dependent enhancement of glycolysis, or both remains to be determined.

Interestingly, normalization of glucose uptake was not accompanied by recovery of downstream metabolic flux measured by hyperpolarized ^13^C MRSI. If anything, pyruvate-to-lactate and pyruvate-to-bicarbonate conversion showed a tendency toward further reduction following terazosin treatment. Previous studies have shown that α1-adrenergic receptor blockade reduces cerebral glucose utilization in the normal brain (40), consistent with the present study. One possible explanation is that α1-adrenergic blockade may reduce glucose utilization by interfering with the astrocytic glutamate uptake pathway proposed to be stimulated by α1-adrenergic signaling, thereby decreasing the metabolic demand associated with glutamate clearance (19, 36). However, this mechanism alone is unlikely to explain the persistent reduction in downstream pyruvate metabolism, suggesting that additional metabolic alterations remain after terazosin treatment. The tendency toward further reduction in pyruvate conversion following terazosin treatment raises the possibility that α1-adrenergic signaling may contribute to maintaining downstream metabolic processing during colitis. Because β -adrenergic signaling is a major regulator of astrocytic glycogenolysis and lactate production (41–43), altered interactions among adrenergic pathways may contribute to this dissociation between glucose uptake and downstream metabolism. Although these mechanisms remain to be experimentally established, these data further support the presence of impaired astrocyte-associated metabolic regulation in colitis mice.

An intriguing observation was that the timing and magnitude of colitis-induced transcriptional responses differed substantially across brain regions. The majority of brain subregions exhibited transient transcriptional changes, paralleling the transient changes observed in metabolites. In contrast, some regions showed more prominent transcriptional changes during the recovery period than during active phase, despite the recovery of peripheral symptoms. Whether these alterations reflect a delayed response to colitis-induced systemic stress or an active recovery program remains unknown. Mechanistically, these alterations occurred in the context of not only intestinal changes, including inflammation and gut microbiome alterations (44), but also systemic responses such as body weight loss, malnutrition (45), and broader metabolic and physiological disturbances (5, 46). Because these systemic signals are conveyed to the brain through distinct humoral, autonomic, neuroendocrine, and neuromodulatory routes (47–49), individual brain regions may be differentially exposed to and affected by specific components of the systemic response. In addition, regional differences in cellular composition, metabolic demand, and recovery capacity may further contribute to the heterogeneous temporal patterns observed here. Such regional heterogeneity suggests that the brain does not respond uniformly to intestinal inflammation but instead undergoes a spatially heterogeneous and temporally dynamic adaptation to systemic stress.

Notably, the observed metabolic alterations were substantially more pronounced in the hippocampus than in the cortex. Under other pathological conditions accompanied by high neuronal activity or energy deprivation, selective vulnerability of the hippocampus has been reported (50, 51). The hippocampus supports sustained synaptic plasticity, memory formation, and adult neurogenesis, all of which impose substantial energetic demands (18, 52, 53). Taken together, hippocampal sensitivity to systemic metabolic stress may therefore reflect, at least in part, its high energy demand. Notably, the correlations involving myo-inositol strengthened in the hippocampus while weakening in the cortex, and the glutamate-lactate relationship, already strong in the control hippocampus, was maintained there while being lost in the cortex. This regional divergence suggests reorganization of astrocyte–neuron metabolic coupling, potentially involving the astrocyte–neuron lactate shuttle (ANLS). In hippocampal stratum radiatum, astrocytes form territories that contain ∼140,000 synapses. Of these, ∼57% have juxtaposed astrocyte leaflets, whereas in the cortex, this number may be as low as ∼30% (54). These relatively extensive astrocytic associations with synapses in the hippocampus may increase its dependence on astrocyte-mediated metabolic support and could contribute to the greater metabolic alterations observed in this region.

Why the hippocampus should be the region in which coupling is most disturbed bears directly on the interpretation offered in the title, and three observations converge on an answer. First, the dissociation that defines the phenotype was itself regionally graded: glucose uptake rose while pyruvate-to-lactate and pyruvate-to-bicarbonate conversion fell, most prominently in the hippocampus. Entry and disposal of glucose moving in opposite directions within the same region is difficult to accommodate within a single cell type, and is what would be expected if the division of metabolic labour between neurons and astrocytes were disturbed, rather than if either compartment were uniformly suppressed. Second, the astrocytic machinery that implements that division was selectively downregulated in the hippocampus: Slc1a3, Kcnj10 and Aqp4, which together govern glutamate clearance, potassium buffering and water handling at the perisynaptic astrocytic process, were all reduced, whereas connexin transcripts were preserved. It was therefore the supply apparatus, rather than the structural connectivity of the astrocytic network, that changed. Third, the two regions differed in how their energy state responded: cortical phosphocreatine rose during active colitis and fell at recovery across two successive cycles, whereas the hippocampus showed no equivalent adjustment, and glutathione was invariant in both. The hippocampus thus combines the highest dependence on astrocyte-supplied substrate with the strongest suppression of the astrocytic supply programme and the least evidence of a compensatory shift in energy state — a combination better described as a disturbance of neuron-glia metabolic coupling than as a change in the metabolism of either cell type alone.

Inflammatory bowel disease is frequently associated with cognitive dysfunction, affective disturbances, and reduced quality of life (55, 56). Although neuroinflammatory mechanisms have often been emphasized in the pathogenesis of these symptoms (57–59), our findings suggest that metabolic dysregulation may represent an additional and potentially independent contributor. The emergence of substantial metabolic remodeling without DTI-detectable microstructural change and without a transcriptional reactive-astrocyte or microglial signature in this exploratory spatial dataset suggests that altered cerebral energy handling and neuron-glia metabolic coordination may precede detectable tissue injury. Because no protein-level assessment of astrocytic or microglial reactivity was performed, the absence of overt gliosis should be regarded as provisional.

Several limitations should be considered when interpreting the present findings. First, the spatial transcriptomic analysis was performed on a limited number of samples, and the identified transcriptional changes should therefore be considered hypothesis-generating. Nevertheless, key transcriptional alterations observed in this study were consistent with previous transcriptomic studies of DSS-induced colitis (11), supporting the biological plausibility of the dataset despite the limited sample size. Another limitation concerns the interpretation of the terazosin experiments. Because terazosin exerts its effects through both α1-adrenergic receptor blockade and PGK1 activation (39, 60), and because both molecular targets are expressed across multiple cell types, the cellular mechanisms underlying its effects on brain metabolism during DSS-induced colitis remain incompletely understood. Future studies using cell-type-specific approaches will be required to better define the mechanisms involved. Several further limitations should be noted. All imaging was performed under isoflurane anaesthesia, which suppresses noradrenergic tone and astrocytic Ca2+ signalling, so the magnitude, and possibly the direction, of the changes reported here may differ in the awake state (64). This caveat bears with particular force on the terazosin experiment, which targets the same adrenergic system that anaesthesia modulates. Cerebral blood flow and plasma glucose were not measured at the time of tracer injection; because both FDG uptake and hyperpolarized [1-^13^C]pyruvate conversion ratios are sensitive to substrate delivery, and colitis mice lost substantial body weight, a perfusion- or glycaemia-driven contribution cannot be fully excluded. Astrocytic connexin expression was examined only at the transcript level, in an exploratory spatial dataset with a single animal per condition, and gap-junctional coupling and hemichannel activity were not assessed functionally; the network interpretation offered above is therefore a hypothesis to be tested rather than a measurement reported here. Astrocyte networks frequently interconnect anatomically distant regions, so the assumption that the cortex provides an unaffected internal reference for the hippocampus may not hold, and the regional contrast reported here should be read as a difference in degree rather than as a comparison against an uninvolved region. Sample sizes for the imaging experiments were small (for 1H-MRS, n = 5, 5, 8, 7, 7, 7 and 5 per region for control, aged control, DSS1, recovery1, DSS2, recovery2 and recovery3, respectively; for FDG-PET, n = 4 control and 3 DSS in the initial comparison and n = 4, 6 and 5 for control, DSS and DSS plus terazosin; for [^18^F]FMeNER-PET, n = 4 per group; and for hyperpolarized [1-^13^C]pyruvate MRSI, n = 5 per group), and the correlation analyses pool repeated measurements from the same animals, so these results are descriptive and require confirmation in an independent cohort. Finally, only male mice were studied; given the sex differences in both inflammatory bowel disease and affective disorders, generalisation to females requires separate confirmation.

## Materials and Methods

### Mice

A total of 117 adult male C57BL/6J mice (7–32 weeks of age, depending on the experiment, The Jackson Laboratory Japan, Inc., Kanagawa, Japan) were used for experiments. Mice were housed in their cages at 25°C under a dark/light cycle every 12 hours, with lights on at 8:00 a.m. All animal experimental procedures in the present study were performed according to the National Research Council Guide for the Care and Use of Laboratory Animals and were approved by the Animal Ethics Committee of the National Institutes for Quantum Science and Technology (approval number: 23-1021-2).

### Drug administration

Colitis was induced by administering 2% dextran sulfate sodium to mice in their drinking water (*28*). Terazosin was administered intraperitoneally (4mg/kg) once daily during the 7-day DSS treatment period (*29*).

### Histological staining

Hematoxylin and eosin (HE) staining was performed according to the previous study (*30*). Briefly, the colon was fixed in 10% formalin, embedded in paraffin, sectioned, deparaffinized, and stained with HE. For Sirius Red staining, paraffin-embedded colon sections were deparaffinized, stained with Sirius Red using standard histological procedures, dehydrated, cleared, and mounted for microscopic examination.

### Glycogen assay

Mice were euthanized by microwave fixation system (MMW-05, Muromachi Kikai Company, Japan). The hippocampus, cortex, and hypothalamus were dissected, weighed, and frozen in liquid nitrogen, then stored at –80°C. On ice, 200 µL of Milli-Q water was added per 10 mg of tissue, and the sample was homogenized using a magnetic pestle. The homogenate was heated at 100°C for 10 minutes, then centrifuged at 18,000 × g for 10 minutes, and the supernatant was collected. Glycogen concentration was measured using a colorimetric assay (Abcam, Ab65620), according to the manufacturer’s protocol. Absorbance was measured using a microplate reader controlled by BioTek Gen5 software (Agilent Technologies, La Jolla, CA), and glycogen concentrations were calculated from the standard curve.

### PET imaging

PET scans were performed using a small-animal PET scanner (Inveon/Siemens, Knoxville TN, USA). Prior to PET scanning, mice were anesthetized with 1.5-2.0% (v/v) isoflurane, and a homemade polyethylene catheter fitted with a 29-gauge needle was inserted into the tail veins for a bolus injection of FDG (purchased from PDRadiopharma Inc, Tokyo, Japan) or [^18^F]FMeNER , which was synthesized in-house as previously described (62). Four mice were subsequently secured head-to-head in a custom-designed chamber and positioned at the center of the scanner field of view. Their body temperature was maintained using a T/Pump (TP401, Gaymer Industries, Orchard Park, NY, USA), and isoflurane anesthesia was maintained throughout the PET scan. Dynamic emission scans were acquired immediately after intravenous injection of FDG (4.37 ± 0.74 MBq) or [^18^F]FMeNER (5.42 ± 0.37 MBq) in 3D list mode with an energy window of 350–750 keV. For FDG, data were acquired for 60 min using frames of 4 × 1 min, 8 × 2 min, and 8 × 5 min. For [18F]FMeNER, data were acquired for 90 min using frames of 4 × 1 min, 8 × 2 min, and 14 × 5 min. Dynamic PET images (0.796-mm slice thickness) were reconstructed by filtered back-projection using a Hanning filter with a Nyquist cutoff of 0.5 cycles per pixel. Time–activity curves (TACs) were generated using PMOD software (version 3.4; PMOD Technologies, Zurich, Switzerland) from manually defined regions of interest (ROIs). For FDG-PET, radioactivity was expressed as standardized uptake value (SUV), and the area under the curve (AUC) was calculated from TACs acquired between 30 and 60 min post-injection. For [^18^F]FMeNER-PET, NET availability was quantified as the standardized uptake value ratio (SUVR), using the whole brain as the reference region. SUVR was calculated from TACs acquired between 30 and 90 min post-injection.

### ^1^H-MRS measurement and analysis

^1^H-MRS acquisitions were performed using a 7.0-T Bruker MRI scanner (20 cm bore, Biospec, Avance-III system, Bruker Biospin, Ettlingen, Germany) equipped with a two-channel phased-array cryogenic surface coil for transmission and reception (mouse brain cryoprobe, Bruker Biospin). The scanner was operated using ParaVision 360 V3.7 software (Bruker BioSpin). Mice were anesthetized with 1.5±0.3% (v/v) isoflurane, and spectra were acquired using a point-resolved spectroscopy (PRESS) sequence (TR/TE = 4000/20ms). Spectra were acquired from VOIs positioned in the cortex (1.2 × 2.5 × 3.0 mm^3^) and dorsal hippocampus (1.2 × 2.0 × 2.2 mm^3^), with 192 and 256 averages, respectively. Water suppression was performed using variable power and optimized relaxation delays (VAPOR). Spectra were analyzed using LCModel (version 6.3-1L, Stephen Provencher) without preprocessing and fitted to a linear combination of a simulated basis set of 21 metabolites: alanine (Ala), aspartate (Asp), phosphocholine (PCh), creatine (Cr), phosphocreatine (PCr), GABA, glutamine (Gln), glutamate (Glu), glutathione (GSH), glycine, *myo*-inositol (Ins), lactate (Lac), *N*-acetylaspartate (NAA), *scyllo*-inositol, taurine (Tau), glucose (Glc), *N*-acetylaspartylglutamate (NAAG), glycerophosphocholine (GPC), phosphorylethanolamine (PE), serine (Ser), and β-hydroxybutyrate. The unsuppressed water signal acquired from the same VOI was used as an internal reference for absolute metabolite quantification. Metabolite inclusion was decided at the level of the metabolite rather than the individual estimate, on the principle that the relevant question is whether a metabolite is measurable with a given protocol rather than whether a particular spectrum should be discarded (*31*). For each metabolite the median CRLB was computed in the control animals only (n = 10 per region), and metabolites whose control median exceeded 30% in either region were not analyzed; glycerophosphocholine and N-acetylaspartylglutamate, which were poorly conditioned individually, were retained only within the composite measures GPC+PCh and NAA+NAAG (Supplementary Table 2). No individual estimates were excluded, so every animal contributes to every analyzed variable and no group-dependent selection is introduced. All variables reported here met this criterion, the highest control median being 22% for glucose in the hippocampus. For the metabolite pairs shown in Fig. 4F,G no estimates were missing, so every animal in each group contributed to every coefficient (n = 10, 15 and 14 for the control, DSS and recovery groups, respectively). For metabolite covariance analysis, 18 variables were analyzed, including 10 individual metabolites (Asp, GABA, Glc, Gln, Glu, GSH, Ins, Lac, NAA, and Tau), four metabolite sums (GPC+PCh, NAA+NAAG, Cr+PCr, and Glu+Gln), and four metabolite ratios (Glu/GABA, Asp/Glu, PCr/Cr, and Gln/Glu). For each variable, Ctrl and Ctrl-L data were pooled as the control group, DSS1 and DSS2 data as the DSS group, and Rec1 and Rec2 data as the Rec group. Correlations between pairs of variables were assessed using Pearson’s or Spearman’s correlation coefficients, as appropriate based on the distribution of the data. Metabolite values returned as zero by LCModel (failed fits, predominantly lactate) were treated as missing and excluded pairwise; accordingly, pairwise n varied across variable pairs. The control group comprised the pooled 2.5- and 7-month cohorts (n = 10 per region) and the DSS group the pooled first and second DSS cycles (n = 15 per region). All possible pairs among the 18 variables were analyzed, and the corresponding correlation coefficients were visualized using color-coded correlation matrices using Microsoft Excel and GraphPad Prism (version 11.1.0). Because the DSS and Rec groups pool repeated measurements obtained from the same animals, the pooled correlation coefficients are reported as descriptive statistics, and no inferential comparison of correlation strength between groups was performed.

### Hyperpolarized ^13^C MRSI

[1-^13^C]Pyruvic acid (24 µL; CLM-8077-PK, Cambridge Isotope Laboratories) was mixed with 25 mM OX063 (Polarize ApS, Frederiksberg, Denmark) and hyperpolarized at 1.3 K and 6.7 T in a SpinAligner dDNP polarizer (Polarize ApS). Microwave irradiation was applied at 187.84 GHz and 22 mW for 1 h according to the manufacturer’s instructions. At maximum polarization, dissolution was performed with 3.2 mL of a superheated alkaline buffer containing 40 mmol/L tris(hydroxymethyl)aminomethane (819620, MP Biomedicals, Irvine, CA, USA), 50 mmol/L sodium chloride (191-01665, FUJIFILM Wako, Osaka, Japan), 0.27 mmol/L EDTA (195173, MP Biomedicals, Irvine, CA, USA), and 80 mmol/L sodium hydroxide (31511-05, Nacalai Tesque, Kyoto, Japan). The final pyruvate concentration after dissolution and neutralization was approximately 80 mmol/L. All hyperpolarized MR studies were performed on a BioSpec 3.0-T preclinical scanner (Bruker BioSpin) with a ^1^H–^13^C dual-tuned surface transmit/receive coil (Takashima Seisakusho, Tokyo, Japan) (*32*, *33*)The scanner was operated using ParaVision 360 V3.7 software (Bruker BioSpin). After positioning inside the magnet, axial, sagittal, and coronal two-dimensional localizer images were acquired with a RARE sequence (TR = 2,400 ms, TE = 12 ms, RARE factor = 10, four averages, one repetition, field of view = 24 × 24 mm, matrix = 192 × 192, flip angle = 90°). An 8-mm coronal slab for MRSI was positioned to cover the whole brain. The targeted brain volume was shimmed using B0 map-based and localized shimming procedures provided by Bruker to reduce the localized proton linewidth to approximately 10–20 Hz (mean ≈ 15 Hz). Each mouse was injected intravenously via a tail vein catheter with hyperpolarized [1-^13^C]pyruvate solution at a dose of 10 µL/g body weight and at a rate of approximately 50 μL/s. ^13^C MRSI was performed using an FID-based chemical shift imaging sequence starting 4 s after injection of hyperpolarized [1-13C]pyruvate (flip angle = 10°, TR = 85 ms, TE = 1.245 ms, coronal slice thickness = 8 mm, five temporal repetitions, field of view = 24 × 24 mm, matrix = 12 × 12; total scan time = 61 s). Hyperpolarized 13C metabolite maps were generated by extracting the peak height of each metabolite and overlaying the resulting maps on proton T2-weighted images. For quantitative analysis, spectra were obtained by summing all five temporal repetitions. MRSI data were analyzed using custom programs written in MATLAB (MathWorks, Natick, MA, USA). FID data were Fourier transformed, and spectra from regions of interest were extracted and summed where appropriate. The [1-^13^C]lactate-to-[1-^13^C]pyruvate and [^13^C]bicarbonate-to-[1-^13^C]pyruvate ratios were quantified from the respective peak heights.

### Spatial transcriptomics

After anesthesia, mice were transcardially perfused using a perfusion fixation toolkit (INT-PFTS-M, GenoStaff, Tokyo, Japan) with phosphate-buffered saline (PBS) for approximately 5 min, followed by 4% paraformaldehyde (PFA) for 1 h. Brains were dissected and post-fixed in 4% PFA at room temperature for 1 week, washed with PBS, and stored in 70% ethanol at 4°C. Fixed brain samples were sectioned at a thickness of 10µm using a cryostat and mounted onto Superfrost plus glass microscope slides (12-550, fisher scientific).

Following HE staining and imaging, tissue sections on Visium slides were permeabilized to release mRNA for capture. The optimal permeabilization time of 9 min was determined in a Visium Tissue Optimization experiment. cDNA synthesis and library preparation were performed using the Visium Spatial Gene Expression Slide and Reagent Kit (10X Genomics). Briefly, reverse transcription was performed using a template-switch oligonucleotide, and cDNA was amplified with the number of amplification cycles determined based on qPCR results (KAPA FAST SYBR qPCR master mix, KAPA Biosystems). Amplified cDNA was fragmented, end-repaired, ligated with index adaptors, and size-selected, with purification between step using SPRIselect reagent (Beckman Coulter). The resulting dual-indexed, barcoded libraries were quality-controlled using an Agilent TapeStation and quantified by qPCR using the NEBNext Library Quant Kit for Illumina (New England Biolabs).

Final libraries were diluted to 1.8 nM, pooled, and denatured before sequencing on a NovaSeq platform (Illumina) using a NovaSeq SP 100-cycle sequencing kit with 1% PhiX. Sequencing was performed using the following parameters: Read 1, 28 cycles; Read 2, 90 cycles; Index 1, 10 cycles; and Index 2, 10 cycles.

FASTQ files were aligned to the mouse reference genome (mm10-2020-A), and unique molecular identifier (UMI) counting and spot barcode filtering were performed using Space Ranger (version 3.0.1; 10x Genomics). Positionally barcoded Visium spots were aligned to the corresponding tissue images to obtain spatial coordinates using Loupe Browser (version 5.0.1; 10x Genomics).

### Spatial transcriptomic data analysis

Spatial transcriptomic data from control, DSS, and recovery (Rec) conditions (n = 1 mouse per condition) were analyzed using Seurat in R (R 4.4.2; RStudio 2024.09; Seurat version 5.1.0). Data were normalized using SCTransform, and condition-specific datasets were integrated using Seurat’s SCTransform-based integration workflow. Briefly, 3,000 integration features were selected, integration anchors were identified, and the datasets were integrated. Principal component analysis was performed using RunPCA, followed by graph-based clustering using FindNeighbors and FindClusters and two-dimensional visualization using RunUMAP (dimensions 1–30). Spatial clustering patterns were consistent with anatomical features, and brain regions were manually annotated with reference to the Allen Reference Atlas – Mouse Brain (Allen Institute for Brain Science, 2011).

Differential gene expression between the control and DSS groups and between the control and Rec groups was assessed within each cluster (brain region) using Seurat’s FindMarkers function. Genes with an absolute average log_2_ fold change (FC) ≥ 0.5 and an adjusted P value < 0.05 were classified as differentially expressed. Because each condition was represented by one biological replicate, these comparisons were considered exploratory and were based on spot-level data.

To examine regions corresponding to the MRS regions of interest (ROIs), the hippocampus and cortex were further analyzed. The hippocampal subset was selected based on the spatial clustering results, whereas cortical spots within an ROI approximating the MRS acquisition region were manually selected. To characterize astrocyte-associated expression patterns, the hippocampal and cortical subsets were reclustered separately. STdeconvolve was used to infer latent expression topics and estimate their proportions across spatial spots, allowing us to examine the spatial distribution of topics associated with astrocyte-related gene expression. In the hippocampus, reclustering divided the spots into two clusters. One cluster, comprising spots located outside the cellular layers, showed a higher proportion of astrocyte-associated topics than the other cluster and was selected for further analysis. In the cortex, all spots within the selected ROI were retained because no comparable enrichment of astrocyte-associated topics was observed. The selected hippocampal and cortical subsets were then further processed again and analyzed as described above.

Astrocytic gap-junction transcripts were examined in the same Visium dataset using the annotated hippocampal and dorsal cortical clusters obtained after Harmony batch correction and Louvain clustering (resolution 0.4), rather than the subdivision used for the analyses above. Counts were normalized to library size and log-transformed (scale factor 10,000). Differential expression between conditions was assessed by Wilcoxon rank-sum test on spot-level data; log2 fold changes were computed from the means of the de-logged normalized values, and P values were Bonferroni-corrected across all 19,388 detected genes. Aqp4, Slc1a3 and Kcnj10 were included as reference genes to confirm concordance between the two clustering routes. Spot numbers per condition were 113-133 for the hippocampal cluster and 319-393 for the dorsal cortical cluster. A further section, obtained after two DSS cycles followed by two months of recovery, was acquired but is not included in the present analysis.

Gene Ontology biological process (GO) enrichment analysis was performed using clusterProfiler and org.Mm.eg.db.

For selected glycolysis- and astrocyte–neuron lactate shuttle (ANLS)-related genes, log_2_ FCs were obtained from the control-versus-DSS and control-versus-Rec comparisons in the hippocampal and cortical subsets. The ratio of cortical to hippocampal log_2_ FC shown in Fig. 3L was calculated as cortical log_2_FC divided by hippocampal log_2_FC. The change in DEG number shown in Fig. 2F was calculated as (number of DEGs in Rec − number of DEGs in DSS) / number of DEGs in DSS.

### Diffusion tensor imaging and structural connectivity analysis

Animals were anesthetized with isoflurane (2% induction, 1.5% maintenance). MRI data were acquired using a 7.0-T Bruker MRI scanner equipped with a four-channel phased-array cryogenic quadrature surface coil (CryoProbe). The scanner was operated using ParaVision 360 V3.7 software (Bruker BioSpin). Diffusion-weighted images were acquired using a four-shot segmented spin-echo echo-planar imaging (SE-EPI) sequence with the following parameters: repetition time/echo time = 7000/22.9 ms; number of averages = 2; field of view = 19.2 × 19.2 mm2; matrix size = 128 × 128; 60 slices; isotropic voxel size = 0.15 mm3; 30 diffusion-encoding directions; five non-diffusion-weighted (b = 0) images; and b-value = 1000 s/mm2. The diffusion-gradient duration (δ) and separation (Δ) were 5 and 10 ms, respectively.

Data were converted to NIfTI format using SPM12 (Wellcome Centre for Human Neuroimaging, UK). Diffusion gradient information, including b-vectors and b-values, was obtained using DSI Studio (version “Hou”). A brain mask was semi-automatically generated using the skull-stripping function in BrainSuite23a. A mean b=0 image was generated using MATLAB (R2024a). The DWI data were then denoised and further preprocessed using MRtrix3 (version 3.0.4) in conjunction with FSL to correct for motion and eddy-current-induced distortions. Diffusion tensor metrics, including fractional anisotropy, mean diffusivity, radial diffusivity, and axial diffusivity, were calculated using MRtrix3. The major brain regions available for analysis included the motor cortex (MO), somatosensory cortex (SS), insular cortex (AI), prefrontal cortex (PFC), auditory cortex (AUD), visual cortex (VIS), hippocampus (HPC), amygdala (AMY), dorsal striatum (dSTR), ventral striatum (vSTR), thalamus (Thal), and hypothalamus (TH). Regionally averaged FA values were calculated for these regions by averaging FA values across all voxels within each ROI. Whole-brain tractography was performed using MRtrix3 with anatomically constrained tractography (ACT), dynamic seeding from the white matter fiber orientation distribution (WM-FOD), and backtracking. A total of 30 million streamlines were generated, with streamline lengths restricted to 3–125 mm. Spherical-deconvolution informed filtering of tractograms 2 (SIFT2) was applied to estimate streamline weights. Structural connectivity matrices were then generated using tck2connectome by assigning streamline endpoints to regions in the brain parcellation image using a radial search with a maximum distance of 4 mm. Finally, a natural logarithmic transformation (base e) was applied to the structural connectivity matrix.

### Statistical Analysis

Statistical analyses were performed using Microsoft Excel and GraphPad Prism (version 11.1.0). Data are presented as mean ± SD unless otherwise indicated. Comparisons between two independent groups were performed using two-sided unpaired Student’s *t*-tests, Welch’s t-tests and Mann-Whitney test. Comparisons among three or more groups were performed using One-way ANOVA followed by Tukey’s multiple comparisons test, Kruskal–Wallis test followed by Dunn’s multiple comparisons test, and multiple unpaired t-tests with Welch correction. Correlations between metabolite concentrations were assessed using Pearson’s correlation coefficient or Spearman’s rank correlation coefficient according to the distribution of the data. Statistical significance was defined as *p* < 0.05. No data were excluded from statistical analyses. Sample sizes (*n*) and the statistical tests used for individual experiments are specified in the corresponding figure legends. Statistical methods specific to spatial transcriptomic analyses are described in the corresponding subsection.

## Funding

AMED Grant Number JP24dk0207063 (Y.T.)

AMED Grant Number JP25wm0625126 (Y.T.)

AMED MoonShot 7 Grant Number JP24zf0127012 (Y.T.)

MEXT Promotion of Development of a Joint Usage/ Research System Project: Coalition of Universities for Research Excellence Program (CURE) Grant Number JPMXP1323015488 (Y.T.)

“Frontier of Spin Life sciences (Spin-L)” (Y.T.)

JSPS under the Joint Research Program implemented in association with SNSF (JRPs) Grant Number JPJSJRP20221510 (Y.T.)

JSPS Program for Forming Japan’s Peak Research Universities (J-PEAKS) Grant Number JPJS00420240016 (Y.T.)

JSPS KAKENHI Grant Number JP25K10974 (Y.T.)

## Author contributions

Conceptualization: MO, YT

Methodology: MO, TY, KK, YM, ZMR, TT, YT

Investigation: RK, MO, TY, KH, KO, AU, CY, EY, HT, KK, YM, ZMR, TT, YT

Visualization: RK, MO, TY, YT

Supervision: MO, YT

Writing—original draft: RK, MO, YT

Writing—review & editing: RK, MO, TY, KH, KO, AU, HT, KK, YM, ZMR, TT, YT

## Data and materials availability

The RNA-sequencing datasets will be deposited in the NCBI Gene Expression Omnibus (GEO) and will be publicly accessible upon publication (accession no. pending).

---

**Supplementary Table 1.** Astrocytic gap-junction and reference transcripts in the Visium dataset. Differential expression between conditions in the annotated hippocampal and dorsal cortical clusters. Wilcoxon rank-sum test on spot-level data; log2 fold changes computed from the means of the de-logged normalized values; P values Bonferroni-corrected across all 19,388 detected genes. Aqp4, Slc1a3 and Kcnj10 are included as reference genes. pct.1 and pct.2 denote the fraction of spots with non-zero expression in the DSS and control groups, respectively. One animal per condition; P values are spot-level and do not constitute animal-level inference.

| Region | Phase | Gene | n spots (DSS) | n spots (control) | log2FC | pct.1 | pct.2 | P | Adjusted P |
|---|---|---|---|---|---|---|---|---|---|
| Hippocampus | Acute | Gja1 | 122 | 133 | -0.353 | 0.97 | 0.99 | 0.00824 | 1 |
| Hippocampus | Acute | Gjb6 | 122 | 133 | 0.168 | 0.9 | 0.89 | 0.248 | 1 |
| Hippocampus | Acute | Panx1 | 122 | 133 | -0.01 | 0.19 | 0.23 | 0.495 | 1 |
| Hippocampus | Acute | Aqp4 | 122 | 133 | -0.73 | 0.52 | 0.86 | 6.68e-08 | 0.0013 |
| Hippocampus | Acute | Slc1a3 | 122 | 133 | -0.814 | 0.91 | 1 | 3.62e-13 | 7.03e-09 |
| Hippocampus | Acute | Kcnj10 | 122 | 133 | -0.662 | 0.81 | 0.98 | 4.9e-09 | 9.5e-05 |
| Hippocampus | Acute | Gfap | 122 | 133 | -0.113 | 0.95 | 0.99 | 0.168 | 1 |
| Hippocampus | Recovery | Gja1 | 116 | 133 | 0.095 | 1 | 0.99 | 0.383 | 1 |
| Hippocampus | Recovery | Gjb6 | 116 | 133 | -0.022 | 0.87 | 0.89 | 0.519 | 1 |
| Hippocampus | Recovery | Panx1 | 116 | 133 | -0.031 | 0.14 | 0.23 | 0.0899 | 1 |
| Hippocampus | Recovery | Aqp4 | 116 | 133 | 0.072 | 0.83 | 0.86 | 0.481 | 1 |
| Hippocampus | Recovery | Slc1a3 | 116 | 133 | -0.315 | 0.97 | 1 | 0.00331 | 1 |
| Hippocampus | Recovery | Kcnj10 | 116 | 133 | 0.064 | 0.94 | 0.98 | 0.756 | 1 |
| Hippocampus | Recovery | Gfap | 116 | 133 | 0.231 | 1 | 0.99 | 0.0612 | 1 |
| Dorsal cortex | Acute | Gja1 | 393 | 369 | -0.084 | 0.97 | 0.99 | 0.0704 | 1 |
| Dorsal cortex | Acute | Gjb6 | 393 | 369 | 0.353 | 0.98 | 0.93 | 1.56e-20 | 3.03e-16 |
| Dorsal cortex | Acute | Panx1 | 393 | 369 | -0.015 | 0.34 | 0.43 | 0.179 | 1 |
| Dorsal cortex | Acute | Aqp4 | 393 | 369 | -0.224 | 0.47 | 0.77 | 2.61e-15 | 5.06e-11 |
| Dorsal cortex | Acute | Slc1a3 | 393 | 369 | -0.44 | 0.92 | 1 | 8.31e-33 | 1.61e-28 |
| Dorsal cortex | Acute | Kcnj10 | 393 | 369 | -0.566 | 0.89 | 0.97 | 3.34e-44 | 6.47e-40 |
| Dorsal cortex | Acute | Gfap | 393 | 369 | 0.069 | 0.31 | 0.29 | 0.175 | 1 |
| Dorsal cortex | Recovery | Gja1 | 372 | 369 | 0.125 | 0.99 | 0.99 | 0.00597 | 1 |
| Dorsal cortex | Recovery | Gjb6 | 372 | 369 | -0.029 | 0.88 | 0.93 | 0.1 | 1 |
| Dorsal cortex | Recovery | Panx1 | 372 | 369 | 0.009 | 0.34 | 0.43 | 0.403 | 1 |
| Dorsal cortex | Recovery | Aqp4 | 372 | 369 | -0.016 | 0.63 | 0.77 | 0.213 | 1 |
| Dorsal cortex | Recovery | Slc1a3 | 372 | 369 | 0.003 | 0.99 | 1 | 0.704 | 1 |
| Dorsal cortex | Recovery | Kcnj10 | 372 | 369 | -0.086 | 0.97 | 0.97 | 0.0422 | 1 |
| Dorsal cortex | Recovery | Gfap | 372 | 369 | 0.107 | 0.38 | 0.29 | 0.000437 | 1 |

**Supplementary Table 2.** Metabolite-level inclusion based on control-group CRLB. Median Cramér–Rao lower bounds computed in control animals only (n = 10 per region: five at 2.5 months and five at 7 months). Inclusion was decided per metabolite, not per estimate: a metabolite whose control median exceeded 30% in either region was not analysed. No individual estimates were excluded, so every animal contributes to every analysed variable and no group-dependent selection is introduced. Glycerophosphocholine and N-acetylaspartylglutamate were poorly conditioned individually and were used only within the composite measures GPC+PCh and NAA+NAAG. n.d., not determined (fit failed in all control spectra). Approach after Kreis R, Magn Reson Med 2016;75:15–18.

| Metabolite | Control median CRLB, cortex (%) | Control median CRLB, hippocampus (%) | Decision |
|---|---|---|---|
| NAA | 2.0 | 2.0 | Analysed |
| Tau | 2.0 | 2.0 | Analysed |
| Glu | 3.0 | 3.0 | Analysed |
| Ins | 4.0 | 4.0 | Analysed |
| Gln | 7.0 | 7.0 | Analysed |
| GSH | 7.0 | 8.0 | Analysed |
| PCr | 8.0 | 5.5 | Analysed |
| PCh | 6.0 | 7.0 | Analysed |
| Cr | 9.0 | 7.5 | Analysed |
| GABA | 10.5 | 10.0 | Analysed |
| Asp | 9.5 | 15.0 | Analysed |
| Lac | 13.0 | 15.0 | Analysed |
| Glc | 17.0 | 22.0 | Analysed |
| Ala | 20.0 | 15.5 | Analysed |
| PE | 24.5 | 26.5 | Analysed |
| NAAG | 33.0 | 19.0 | Composite only (NAA+NAAG) |
| Ser | 24.5 | 40.0 | Not analysed (control median > 30%) |
| GPC | 73.5 | 76.0 | Composite only (GPC+PCh) |
| Scyllo | 65.5 | n.d. | Not analysed (control median > 30%) |

**Fig. S1.**
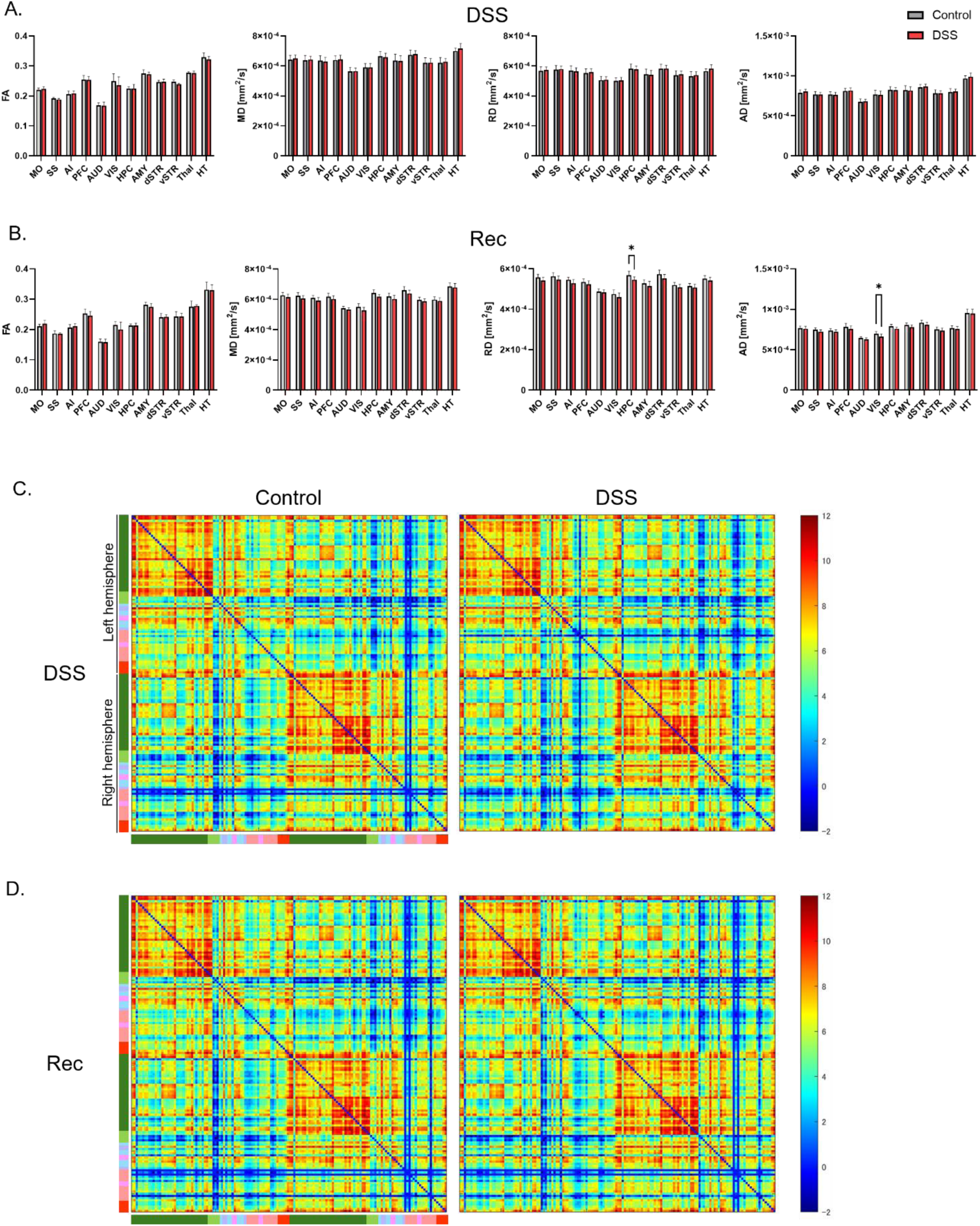
Limited changes in DTI-based structural metrics and structural connectivity in the brain of DSS-induced colitis model. (A, B) Diffusion tensor imaging (DTI)-derived fractional anisotropy (FA), mean diffusivity (MD), radial diffusivity (RD), and axial diffusivity (AD) across brain regions after 1 week of DSS treatment (A) and after a 3-week recovery period following 1 week of DSS treatment (B). Data are presented as mean ± SD. n = 11 (control, both phases), 13 (DSS, DSS phase), and 10 (DSS, Recovery phase). *p* < 0.05. (C, D) Structural connectivity matrices across 132 brain regions of interest(ROIs) in control and DSS-treated mice (C) and in control and recovery mice (D). Color-coded strips along the left and bottom edges indicate broad anatomical classification of the ROIs, with colors corresponding to those used in the Allen Brain Atlas. Matrix values represent the log-transformed number of streamlines connecting each pair of brain regions.. n = 11 (control, both phases), 13 (DSS, DSS phase), and 10 (DSS, Recovery phase).

**Fig. S2.**
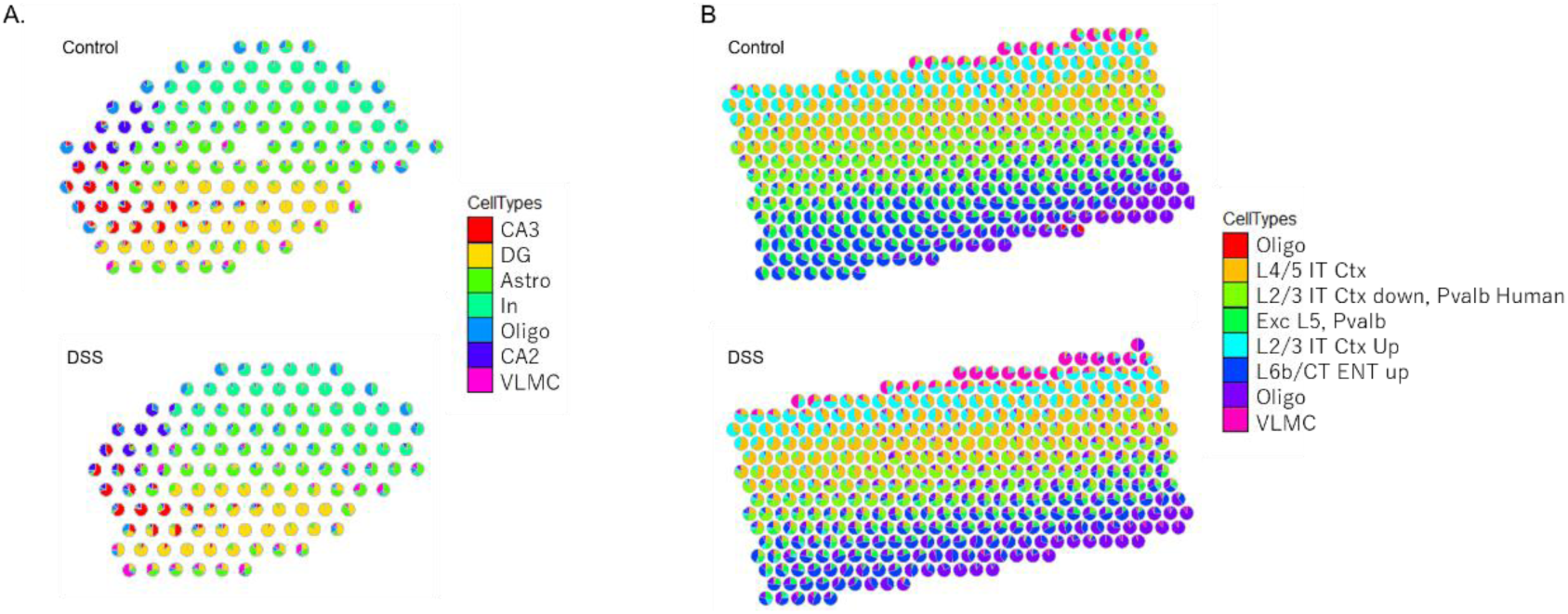
Cell-type inference in hippocampal and cortical transcriptomic data. (A) Estimated cell-type proportions for each hippocampal spot from spatial transcriptomic data, with cell types inferred using STdeconvolution. (B) Estimated cell-type proportions for each cortical spot from spatial transcriptomic data, with cell types inferred using STdeconvolution.

**Fig. S3.**
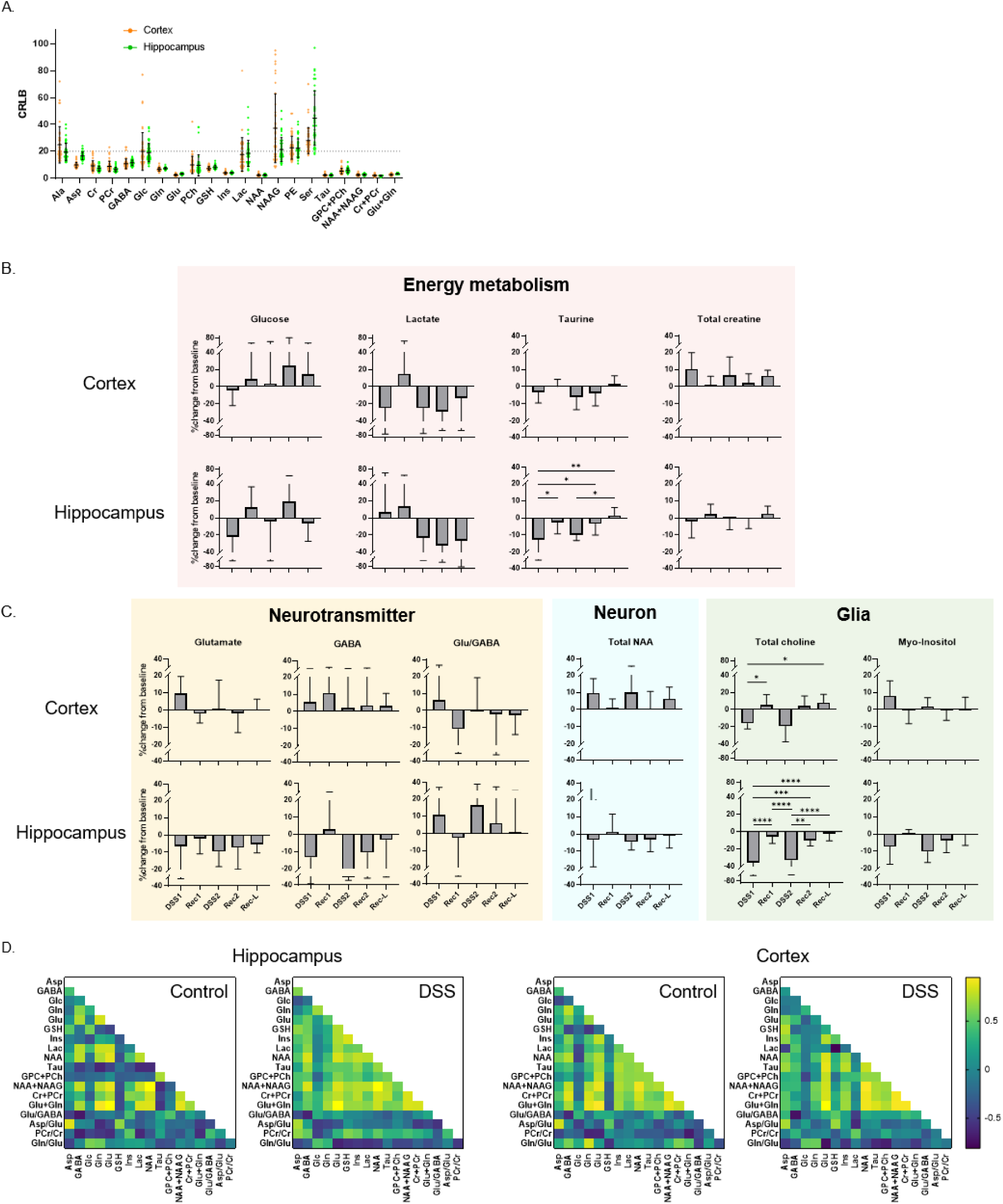
Altered brain metabolite profiles in a DSS-induced colitis model. (A) Cramér–Rao lower bounds (CRLBs) for all metabolites assessed using MRS. The dotted line (20%) indicates the criterion for inclusion in further analysis. (B, C) Percentage changes in the concentrations of metabolites associated with energy metabolism, neurotransmission, neuronal integrity, and glial function in the cortex and hippocampus across the experimental timeline. For each time point (DSS1, Rec1, DSS2, Rec2, and Rec-L), percentage changes were calculated relative to the control group. n = 5 (Ctrl), 8 (DSS1), 7 (Rec1), 7 (DSS2), 7 (Rec2), and 5 (Rec-L) mice per group. Data are presented as mean ± SD. Statistical comparisons were performed using one-way ANOVA followed by Tukey’s multiple-comparisons test. *p < 0.05, **p < 0.01, ***p < 0.001, and ****p < 0.0001. (D) Correlation matrices of all quantified metabolites in the cortex and hippocampus of control and DSS-treated mice. For this analysis, the control group comprised data from Ctrl1 and Ctrl-L (n = 10), whereas the DSS group comprised data from DSS1 and DSS2 (n = 15). Pairwise associations between metabolites were assessed using Pearson’s correlation coefficient.

**Fig. S4.**
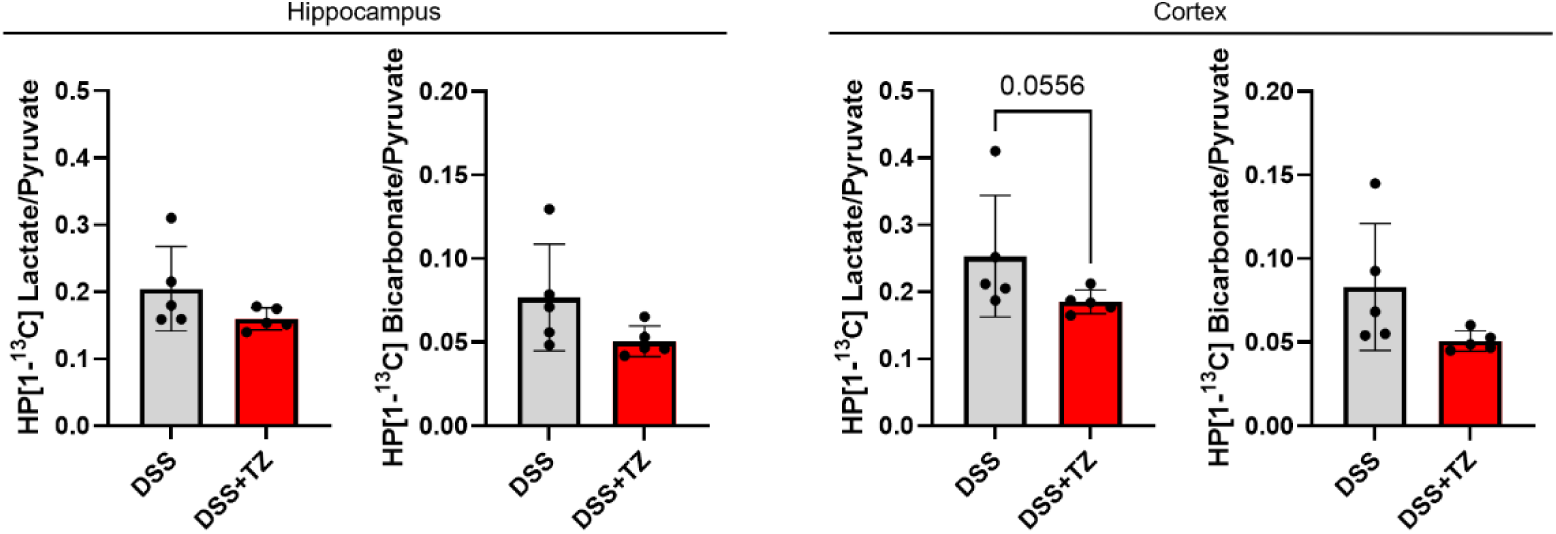
Effect of terazosin on pyruvate metabolic flux in a DSS-induced colitis model. Quantification of the [1-¹³C]lactate-to-[1-¹³C]pyruvate and [¹³C]bicarbonate-to-[1-¹³C]pyruvate ratios in hippocampus- and cortex-containing regions. ¹³C MRSI was initiated 4 s after injection of hyperpolarized [1-¹³C]pyruvate. Data are presented as mean ± SD. n = 5 mice per group. Statistical comparisons were performed using Welch’s t-tests or Mann-Whitney test, as appropriated based on the distribution of the data.

